# Three-Hinge Gyri in the Human Cerebral Cortex: Test-Retest Reliability, Individual Specificity, and Population-Level Reproducibility

**DOI:** 10.64898/2026.12.15.774294

**Authors:** Minheng Chen, Tong Chen, Jiale Cheng, Xiuyu Dong, Tianming Liu, Gang Li, Dajiang Zhu

## Abstract

Three-hinge gyri (3HGs) are cortical folding landmarks characterized by the convergence of three gyral crests. Previous studies have documented substantial inter-individual variability in their number, location, and morphology, alongside recurring spatial patterns at the population level. However, the consistency with which individual 3HGs can be identified across repeated MRI acquisitions, and the extent to which their spatial distributions are reproducible, remain poorly understood. Here, we investigated the test–retest reliability, individual specificity, and population-level reproducibility of 3HGs using repeated structural MRI acquisitions from three independent datasets: HCP-YA, Kirby21, and OASIS-1. Across datasets, 87–91% of 3HG landmarks were matched within a geodesic distance of 5 mm between acquisitions, with median localization differences of 1.4–1.7 mm. Regional patterns of landmark reliability were also consistent across datasets. The spatial distributions of 3HGs showed substantially greater similarity within individuals than between individuals, with a mean similarity difference of 0.59 in HCP-YA. This individual specificity persisted after accounting for sulcal depth, mean curvature, and gyral skeleton geometry. At the population level, 3HG density maps showed high test–retest spatial correlation (***r*= 0.95**), whereas the correspondence of template landmarks and agreement between cortical partitions increased with sample size. These findings demonstrate that 3HGs can be reliably identified across repeated MRI acquisitions and exhibit stable individual-specific and population-level spatial organization, although the reproducibility of anatomical templates depends on sample size.

## 1 Introduction

Cortical folding arises during brain development through spatially heterogeneous cortical expansion and tissue deformation, producing the intricate arrangement of gyri and sulci that characterizes the human cerebral cortex [1, 2]. Although major cortical folds follow broadly conserved anatomical patterns, their location, geometry, and branching architecture vary considerably across individuals [3]. Such anatomical variability is evident not only in the overall configuration of gyri and sulci but also in their local shapes, branching patterns, and spatial relationships. These finer-scale morphological features provide a more detailed description of cortical folding than can be obtained from global or regional measures of gyrification alone. In particular, local folding landmarks offer spatially identifiable anatomical features through which similarities and differences in cortical organization can be examined across individuals. Studies of sulcal pits [4–7] and gyral peaks [8, 9] have identified characteristic regional concentrations of these landmarks, alongside substantial inter-individual variability in their precise locations. The presence of recurring spatial distributions despite variability in individual landmark locations suggests that local cortical folding has both individual-specific and population-level patterns of organization.

Three-hinge gyri (3HGs) are distinctive cortical folding patterns formed at junctions where three gyral crests converge. Early studies characterized these structures through cortical surface profiles [10], while subsequent graph-based approaches, including GyralNet, enabled their systematic identification from the branching topology of gyral crest networks [11]. Comparative analyses across primate species have revealed both conserved and species-specific patterns of 3HG organization [12]. In the human cortex, a study of 868 Human Connectome Project participants documented substantial inter-individual variation in the number, location, and morphology of 3HGs, together with recurring regional concentrations across the population [13]. These findings characterize 3HGs as local features of gyral branching whose anatomical configurations vary between individuals while exhibiting recognizable patterns of spatial organization. Beyond their morphological characteristics, 3HGs have been investigated in relation to cortical microstructure and white-matter connectivity. Diffusion MRI studies have reported differences in fiber organization between 3HGs and other gyral regions [14]. More recently, analyses combining ex vivo 7 T diffusion MRI with in vivo observations have identified distinct cortical diffusion properties and superficial white-matter organization at 3HGs compared with other gyral crowns [15]. The relationship between gyral junctions and underlying tissue organization has also been considered in biomechanical models, which have examined how regional cortical growth and fiber organization may contribute to the formation of three-hinge configurations [16]. Studies of structural connectivity have further associated gyral hinges with increased connectivity and prominent roles in cortico-cortical communication [17, 18]. Building on these anatomical and connectivity-related observations, 3HG-derived features have been applied to individualized cortical network analyses and investigations of neurodegenerative disorders, including Alzheimer’s disease and Lewy body dementia [19–22].

Previous studies have used three-hinge gyri to characterize individual differences in cortical morphology and establish anatomical correspondences across individuals [23–26]. One related work has incorporated 3HG and GyralNet distance maps into cortical surface registration [27]. These investigations have advanced the characterization and comparison of gyral junctions across individuals, but the reliability of their identification from repeated MRI acquisitions remains insufficiently understood. The number and spatial locations of detected 3HGs may be influenced by differences in image acquisition, cortical surface reconstruction, registration, and landmark extraction [28]. Such measurement variability complicates the interpretation of inter-individual differences, as observed variations in 3HG distributions may reflect both anatomical differences and inconsistencies in landmark identification. Test–retest investigations of other cortical folding features have demonstrated that the reliability of sulcal pits and regional sulcal morphology varies across anatomical regions and acquisition or processing conditions [29, 30]. For 3HGs, however, their spatial correspondence across independent acquisitions has not been systematically characterized. In particular, similar numbers of detected landmarks across scans do not necessarily indicate that the same gyral junctions have been recovered at corresponding cortical locations.

The spatial distribution of 3HGs also provides a basis for investigating individual differences and recurring patterns of cortical organization. Previous studies have demonstrated that cortical folding morphology contains individual-specific anatomical information that can be consistently recovered across MRI acquisitions [31, 32]. Whether 3HG distributions exhibit comparable individual specificity, particularly beyond that captured by conventional folding measures, remains unclear. At the population level, local folding landmarks exhibit recurring regional concentrations despite variability in their locations across individuals. Population-based representations of sulcal landmarks have been developed to characterize these spatial patterns [7], but the reproducibility of corresponding 3HG distributions has received limited investigation. While population density maps describe the frequency and spatial concentration of 3HGs across individuals, anatomical templates further identify representative landmark locations and their associated cortical regions. The stability of these representations across repeated acquisitions and independently sampled participant groups, including their dependence on sample size, remains to be established.

In this study, we investigated the test–retest reliability, individual specificity, and population-level reproducibility of three-hinge gyri using repeated structural MRI acquisitions from three independent datasets: HCP-YA, Kirby21, and OASIS-1. We examined the consistency of individual 3HG landmarks and their spatial distributions across repeated acquisitions, as well as the reproducibility of population-level anatomical representations. Across datasets, 3HGs showed high spatial reliability and pronounced individual specificity, with recurring population distributions that were consistently recovered across acquisitions. Our findings demonstrate that 3HGs exhibit reproducible spatial organization at both individual and population levels, with stable individual-specific patterns and highly consistent population density distributions, although the reproducibility of discrete anatomical templates depends on sample size.

## 2 Materials and Methods

### 2.1 Datasets and structural MRI processing

Structural MRI data were obtained from three publicly available datasets: the Human Connectome Project Young Adult (HCP-YA) [33], Kirby21 [34], and OASIS-1 [35]. A total of 85 participants with repeated acquisitions were included in the test–retest analyses, and 1,027 additional HCP-YA participants were used for population template construction and sample-size analyses (Table 1).

**Table 1.** Characteristics of the study samples. Age and interval are given as mean *±* SD with the range in parentheses. For HCP-YA, age is the exact age at the first visit, and the interval is the number of days between the first sessions of the test and retest visits. Kirby21 participants were scanned twice on the same day with repositioning. OASIS-1 participants were cognitively normal and right-handed. Each OASIS-1 session comprised four consecutive acquisitions without repositioning, and participants were repositioned between sessions. F, female. M, male.

| Sample | Scanner | *N* | Age (years) | Sex (F/M) | Interval (days) |
|---|---|---|---|---|---|
| HCP-YA template | 3 T Siemens Connectome Skyra | 1,027 | 28.7 ± 3.7 (22–37) | 555/472 | — |
| HCP-YA retest | 3 T Siemens Connectome Skyra | 44 | 30.4 ± 3.3 (22–35) | 31/13 | 135.2 ± 63.2 (18–328) |
| Kirby21 | 3 T Philips Achieva | 21 | 31.8 ± 9.5 (22–61) | 10/11 | Same day |
| OASIS-1 | 1.5 T Siemens Vision | 20 | 23.4 ± 4.0 (19–34) | 12/8 | 20.6 ± 23.9 (1–89) |

- HCP-YA images were acquired on a customized 3 T Siemens Connectome Skyra scanner at 0.7-mm isotropic resolution, using T1-weighted MPRAGE (TR = 2,400 ms, TE = 2.14 ms, TI = 1,000 ms, flip angle = 8°) and T2-weighted SPACE (TR = 3,200 ms, TE = 565 ms) sequences. Of 1,071 participants, 44 underwent a second examination and formed the test–retest cohort. These participants belonged to 25 families, and 36 of them were monozygotic twins. The remaining 1,027 participants, with no overlap with the test–retest cohort, contributed one acquisition each to template construction.
- Kirby21 participants were scanned twice on the same day, with repositioning between examinations, on a 3 T Philips Achieva scanner. The protocol included a T1-weighted MPRAGE sequence (TR = 6.7 ms, TE = 3.1 ms, TI = 842 ms, flip angle = 8°) at 1.0 × 1.0 × 1.2 mm resolution, a three-dimensional T2-weighted acquisition at 1.0 × 0.94 × 0.94 mm, and a dual-echo gradient-echo field map (TE = 8 and 9 ms).
- OASIS-1 participants with a repeat session were scanned on a 1.5 T Siemens Vision scanner using a sagittal T1-weighted MPRAGE sequence (TR = 9.7 ms, TE = 4.0 ms, TI = 20 ms, TD = 200 ms, flip angle = 10°) with a voxel size of 1.0 × 1.0 × 1.25 mm. Each of the two sessions (MR1 and MR2) comprised four consecutive acquisitions without repositioning, and participants were repositioned between sessions. This design allowed both within-session and between-session comparisons. Acquisitions were never averaged, and comparisons involving multiple acquisition pairs were summarised within each participant before statistical analysis.

All images were processed with the HCP structural preprocessing pipelines [36]. HCP-YA surfaces for both visits were taken from the publicly released outputs. Kirby21 and OASIS-1 were processed with HCP Pipelines v6.0 and FreeSurfer 7.4.1 [37, 38]. Kirby21 was processed in HCP-style mode with the T2-weighted image and field-map-based readout-distortion correction, and OASIS-1 was processed in legacy mode using T1-weighted images only. All sessions and acquisitions were processed independently, without longitudinal processing. Individual white surfaces were resampled to the fsaverage ico7 mesh (163,842 vertices per hemisphere) using MSM surface registration [39] with strain-based regularization [40]. Vertices labelled as medial wall or unknown were excluded in the subsequent analyses.

### 2.2 Extraction of individual three-hinge gyral landmarks

Three-hinge gyri (3HGs) were extracted from the white matter surface of each acquisition and hemisphere after resampling to the fsaverage mesh. Each surface was remeshed to a uniform edge length of 0.9 mm using `mris_remesh`, matching the vertex density of native FreeSurfer reconstructions. Mean curvature (*κ*) and sulcal depth were recomputed using FreeSurfer conventions [37], with negative curvature corresponding to convex gyral crowns. Gyral skeletons were reconstructed using our implementation of GyralNet [41], following the framework of Chen et al. [11]. The initial gyral–sulcal partition was determined from sulcal depth and refined using mean curvature, *κ*, with negative values indicating gyral convexity. Sulcal vertices with *κ <* −0.03 were reassigned to the gyral domain. Conversely, local sulcal regions within gyri were identified from vertices with *κ >* 0.06. For each such vertex *c*, refinement was performed when at least one vertex exactly six mesh edges away had *κ >* 0.006, in which case all positively curved vertices within six mesh edges of *c* were assigned to the sulcal domain. Sulcal assignment took precedence where the two criteria overlapped, and isolated vertices were removed after refinement.

Following topology-preserving thinning, portions of narrow gyral branches could remain disconnected from the skeleton. These branches were recovered by examining convex regions of the original gyral domain. Candidate branch termini were located along the original gyral boundaries, and their extent was measured through connected convex vertices from the existing skeleton. This distance was compared with the local gyral half-width, measured from the nearest sulcal boundary. Candidates extending more than six mesh edges beyond the local half-width were retained. Convex regions extending more than 20 mesh rings without reaching the skeleton were treated as isolated gyral regions, while candidate termini within 15 mesh rings were consolidated. The retained termini were connected to the existing skeleton along minimum-cost paths confined to convex vertices (*κ <* 0). The path cost was weighted by 1*/*(*κ*^2^ + 10^−9^), favouring regions of greater negative curvature without admitting sulcal vertices. To limit connections across relatively flat portions of the gyral surface, paths shorter than twice the maximum local gyral half-width were rejected when at least four of their first six vertices had *κ >* −0.1. The same procedure was used to recover the principal and secondary branches of isolated gyral regions. The skeleton was then restricted to its largest connected component, and closely spaced branching junctions were examined for higher-order intersections. Pairs of degree-three junctions separated by no more than four skeleton edges were merged into a single degree-four junction when their surrounding branches could be reconnected without crossing the existing skeleton. This refinement was repeated over three passes. Vertices with degree three or greater in the final skeleton graph were identified as 3HG landmarks and mapped to the nearest vertices of the fsaverage white surface.

### 2.3 Spatial reliability of three-hinge gyri

The number of detected 3HGs was recorded separately for each hemisphere and acquisition. Count reliability was assessed using the intraclass correlation coefficient for single-measure absolute agreement, *i*.*e*., ICC(A,1), together with the absolute and relative differences between repeated measurements. For OASIS-1, within-session ICC was calculated from the first three acquisitions of MR1, whereas absolute count differences were averaged over all within-session acquisition pairs from both sessions. Spatial correspondence between repeated acquisitions was assessed by one-to-one matching of individual 3HG landmarks. Pairwise distances were measured along the registered fsaverage white surface mesh using shortest-path geodesic distance. For a prescribed distance threshold *τ*, an optimal assignment was determined by maximizing the number of admissible pairs and, among assignments of equal cardinality, minimizing their total geodesic distance. The matching rate was defined as

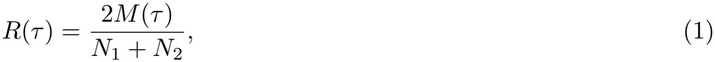

where *M* (*τ*) denotes the number of matched pairs and *N*_1_ and *N*_2_ are the numbers of landmarks detected in the two acquisitions. Matching was evaluated over distance thresholds of 0–15 mm, with *τ* = 0 indicating landmarks occupying identical fsaverage vertices. A threshold of 5 mm was used for the primary analysis, and localization displacement was summarized by the median and 95th percentile of geodesic distances between landmarks matched within 15 mm.

Regional variation in landmark correspondence was assessed using the Desikan–Killiany parcellation [42]. Landmarks were first matched across the entire hemisphere and then assigned to cortical regions according to their locations, regardless of whether paired landmarks belonged to the same region. For each region *r*, the numbers of detected (*N*_*r*_) and matched (*K*_*r*_) landmarks were pooled across participants, with acquisition-pair counts averaged within each OASIS-1 participant. Because each matched pair contributed two landmarks, the pooled counts were halved before model fitting, yielding *n*_*r*_ = *N*_*r*_*/*2 and *k*_*r*_ = *K*_*r*_*/*2. To account for differences in landmark counts across regions, regional matching rates were estimated using an empirical-Bayes beta-binomial model. Within each acquisition condition, the regional matching probability *p*_*r*_ was modelled as *k*_*r*_ | *p*_*r*_ ~ Binomial(*n*_*r*_, *p*_*r*_), *p*_*r*_ ~ Beta(*a, b*), where *a* and *b* were estimated by maximizing the beta-binomial marginal likelihood across regions of both hemispheres. The posterior mean was used as the regional matching rate:

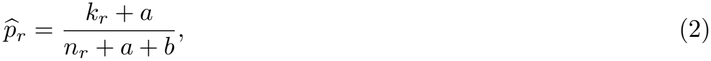

with uncertainty summarized by 95% equal-tailed posterior credible intervals. This approach shrinks estimates from regions with fewer landmarks towards the condition-specific mean, while estimates from regions with larger counts remain closer to their observed matching proportions. For visualization, the regional estimates were centered on the condition-specific mean *a/*(*a* + *b*) and scaled by their between-region standard deviation, using a common colour scale of *±*2.5 standard deviations across conditions. The same analysis was performed with the finer Destrieux parcellation (Supplementary Fig. S1), while regional empirical-Bayes estimates and raw matching proportions are provided in Supplementary Table S9.

The consistency of regional reliability patterns across datasets was assessed using Spearman correlations between their empirical-Bayes estimates. To characterize the variability associated with participant sampling, the HCP-YA Retest cohort was randomly divided into two non-overlapping groups of 20 participants, repeated 200 times. Regional estimates were calculated separately for each group, and their correlations provided a within-dataset reference for comparison. The influence of acquisition conditions on 3HG correspondence was examined in OASIS-1 by comparing repeated acquisitions within sessions and across sessions involving repositioning. Within-session matching included acquisition pairs from both MR1 and MR2, whereas between-session matching included all MR1–MR2 pairs. Matching rates were averaged within participants before calculating paired differences between conditions. Differences in acquisition geometry were assessed using voxelwise image correlations before registration, together with head rotation, translation, and residual white-surface displacement after rigid alignment. Landmark correspondence was also evaluated at the more stringent distance thresholds of 1 and 2 mm.

### 2.4 Individual specificity of three-hinge gyri

To examine individual specificity in the spatial distribution of 3HGs, landmark locations were represented as continuous surface maps using geodesic Gaussian kernels. In contrast to the mean geodesic distance representation used in our previous work [43], these maps capture the local distribution of 3HGs. For each participant *i*, acquisition, and hemisphere, the map was defined as:

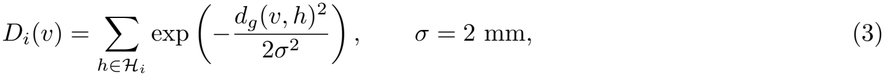

where *d*_*g*_(*v, h*) denotes the shortest-path geodesic distance between surface vertex *v* and landmark *h*. Kernels were truncated at 4*σ*, and spatial similarity was measured by Pearson correlation over the common cortical mask. The similarity between the first acquisition of participant *i* and the second acquisition of participant *j* was defined as 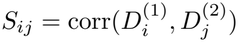. Individual specificity was quantified as the difference between within-subject similarity and the mean similarity to other participants,

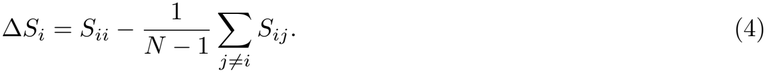

Identification accuracy was defined as the proportion of participants for whom the corresponding repeat acquisition yielded the highest similarity among all candidates. Identification was assessed in both directions. For OASIS-1, pairwise similarities were first averaged across all MR1–MR2 acquisition combinations for each participant pair.

To assess the contribution of cortical folding to individual specificity, the same similarity analysis was performed using sulcal depth, mean curvature, and gyral skeleton maps. The gyral skeleton was represented by a Gaussian transform of the geodesic distance to the nearest skeleton vertex, with *σ* = 2 mm. To examine whether 3HG specificity persisted after accounting for these folding measures, each acquisition’s 3HG map was regressed on the corresponding sulcal depth, curvature, and skeleton maps across cortical vertices. The resulting residual maps were used to recalculate spatial similarity, individual specificity, and identification accuracy. Individual specificity was further examined in the 19 complete monozygotic twin pairs from HCP-YA Retest. For each pair, self-similarity (*S*_self_) was defined as the mean test–retest similarity of the two individuals. Co-twin similarity (*S*_MZ_) was calculated by averaging cross-twin test–retest correlations in both directions, while unrelated similarity (*S*_unrelated_) was averaged across comparisons with participants from other families using the same acquisition pairing. Relative co-twin similarity was defined as:

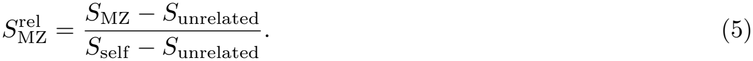

This measure expresses co-twin similarity relative to within-subject and unrelated-subject similarities and was not interpreted as an estimate of heritability.

The sensitivity of 3HG measurements to cortical surface reconstruction was assessed in HCP-YA Retest using FreeSurfer 7.4.1 [37, 38, 44], CIVET 2.1.1 [45, 46], and BrainSuite 23a [47]. For each pipeline, 3HGs were extracted from the reconstructed cortical surfaces and mapped to the fsaverage coordinate system. Landmark correspondence was compared between repeated acquisitions processed by the same pipeline and between pipelines applied to the same acquisition, using one-to-one matching at a 5-mm geodesic distance threshold. Cross-pipeline individual specificity was assessed by comparing continuous 3HG maps from independent MRI acquisitions. For each pair of pipelines, the similarity between participants *i* and *j* was calculated as the mean of two spatial correlations: pipeline *p* at test versus pipeline *q* at retest, and pipeline *p* at retest versus pipeline *q* at test. Individual specificity was then calculated from the resulting similarity matrix using Eq. 4. The sensitivity of 3HG extraction to GyralNet parameters was evaluated using both acquisitions of the 44 HCP-YA Retest participants. Six parameter groups were examined, covering gyral–sulcal refinement, inner-sulcus detection, missing-branch recovery, isolated gyral region detection, branch flatness assessment, and junction merging. Each parameter was varied independently around its default value, yielding 12 alternative settings (Supplementary Table S11. All other parameters and the input cortical surfaces were kept unchanged. For each setting, we recalculated the number of 3HGs, the 5-mm test–retest matching rate, and individual specificity (Δ*S*). We also measured landmark correspondence between the modified and default extractions from the same acquisition using 5-mm one-to-one matching.

### 2.5 Population distribution and template reproducibility

For a group of *N* participants, the population 3HG density was defined as:

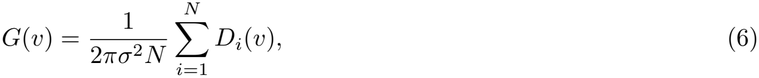

where *D*_*i*_(*v*) is the individual 3HG map defined in Eq. 3, with *σ* = 2 mm. One acquisition per participant was used, with equal participant weights. The resulting density was expressed as the number of 3HGs per unit surface area per participant (mm^−2^). A reference template was constructed from 1,027 HCP-YA participants who were not included in the retest cohort. The template domain comprised vertices with negative sulcal depth on fsaverage, expanded by 2 mm along the cortical surface. Local density maxima exceeding 5% of the global maximum were considered in descending order, retaining only those separated by at least 10 mm from previously selected seeds. The domain was partitioned into geodesic Voronoi regions, followed by five iterations of seed refinement. At each iteration, each seed was relocated to the count-weighted geodesic medoid of the training 3HGs within its region, with candidate locations restricted to vertices containing at least one training landmark. The resulting reference template contained 142 left-hemisphere and 141 right-hemisphere zones. Population density reproducibility was assessed by constructing separate group-level maps from repeated acquisitions of the same participants. HCP-YA Retest and Kirby21 were compared across their two visits. For OASIS-1, the first two acquisitions of MR1 were used for within-session comparisons, whereas the first acquisitions of MR1 and MR2 were used for between-session comparisons. Agreement between density maps was quantified using Pearson spatial correlation and the mean absolute vertexwise difference within the common cortical mask. To account for differences in sample size, density agreement was also evaluated in 1,000 random subsets of 20 participants sampled without replacement. Template reproducibility was assessed by independently constructing templates from the two acquisition-specific group maps using identical parameters. Template seeds were matched one-to-one within a geodesic distance of 5 mm, with the matching rate calculated as in Eq. 1. Seed displacement was defined as the median geodesic distance between seed pairs matched within the same 5-mm threshold. Agreement between the resulting Voronoi partitions was measured using the adjusted Rand index (ARI) over identical gyral-crown vertices. To characterize spatial differences between partitions, vertices were further classified according to whether they belonged to corresponding zones, non-corresponding zones, or zones whose seeds had no match in the other template. As a reference for template agreement between independent participants, 50 pairs of non-overlapping groups of 44 participants were randomly sampled from the HCP-YA template-training cohort. Templates were constructed for each group and compared using the same seed-matching and partition measures. The 44 retest participants were excluded from this pool, although their relatives could be included. Sensitivity to family composition was assessed by repeating the acquisition-specific template construction in 50 subsamples containing 20 of the 25 retest families (34–37 participants per subsample).

The dependence of population reproducibility on sample size was examined using two non-overlapping groups of *n* = 20,40,80,160,320, or 500 participants drawn from the template-training cohort. At each sample size, 20 random splits were generated, and density agreement, seed number, seed matching rate, seed displacement, and partition ARI were evaluated. The reference template constructed from all 1,027 participants was used for comparison of seed number only. To assess the influence of related participants, the sample-size analysis was repeated with family-disjoint groups. Families were assigned as intact units to separate sampling pools until each pool contained at least *n* participants, after which *n* individuals were randomly selected from each pool. This procedure allowed relatives within groups but prevented members of the same family from appearing in both groups. Twenty random splits were generated at each sample size.

### 2.6 Statistical analysis

Left and right hemispheres were analyzed separately, with hemisphere-averaged results indicated where applicable. For OASIS-1, acquisition-pair measurements were averaged within participants before group-level analysis. Count reliability was reported using ICC(A,1) with 95% confidence intervals, together with mean absolute and relative count differences. Bootstrap confidence intervals for participant-level measures were based on 5,000–10,000 resamples, with paired resampling used for within-participant comparisons. For the extraction parameter sensitivity analysis, changes relative to the default setting were evaluated using paired comparisons, with confidence intervals obtained through the family-level bootstrap procedure described below. Results were reported separately for the left and right hemispheres.

To account for related individuals in HCP-YA Retest, the 25 families were used as the resampling units. Confidence intervals for individual specificity were obtained from 10,000 family-level bootstrap samples, retaining all members of each sampled family and both acquisitions. Similarity statistics were recalculated for each bootstrap sample, excluding self-comparisons from between-individual estimates while preserving the multiplicity of sampled families. Participant-level bootstrapping was used for Kirby21 and OASIS-1, whereas the monozygotic twin analysis used complete twin pairs as the resampling units. Confidence intervals for population density correlation and mean absolute difference were estimated using a paired leave-one-out jackknife, excluding the same sampling unit from both acquisition-specific maps. Jackknife resampling was performed at the family level for HCP-YA and at the participant level for Kirby21 and OASIS-1. Correlations were transformed to Fisher’s *z* scale for interval estimation and subsequently back-transformed. The sensitivity to family- versus participant-level resampling is reported in Supplementary Table S8.

Template seed matching, displacement, and partition ARI were reported as full-sample point estimates. Because delete-*d* jackknife estimates varied with the deletion fraction, confidence intervals were not derived from this procedure. Instead, sensitivity to sample composition was assessed using 50 random subsamples containing 80% of participants, together with the family-based subsampling analysis described above. Results from independent random splits, including the sample-size and family-disjoint analyses, were summarized by their means and 2.5th– 97.5th percentiles. These percentile ranges describe variation across sampled groups and were not interpreted as confidence intervals. Cortical vertices and pairwise participant comparisons were not treated as independent observations for statistical inference.

## 3 Results

### 3.1 Test–retest reliability of individual 3HG landmarks

The number of detected 3HGs was comparable across HCP-YA, Kirby21, and OASIS-1, averaging approximately 136–143 landmarks per hemisphere (Supplementary Table S1). Counts were also consistent across repeated acquisitions. In HCP-YA Retest, count reliability was high in both hemispheres (ICC = 0.95 and 0.94 for the left and right hemispheres, respectively), with mean absolute differences of 3.8 and 4.1 landmarks. Kirby21 showed similar reliability (ICC = 0.94 in both hemispheres). In OASIS-1, ICCs ranged from 0.75 to 0.87 across acquisition conditions, while relative count differences remained below 4%. Individual landmarks also showed consistent spatial correspondence across acquisitions (Fig. 2a). At a 5-mm geodesic distance threshold, mean matching rates were 0.886 and 0.888 in the left and right hemispheres of HCP-YA Retest, respectively, compared with 0.908 and 0.909 in Kirby21 and 0.872–0.877 in OASIS-1 (Table 2). Matching rates increased rapidly with distance threshold up to 5 mm and changed relatively little thereafter, exceeding 0.90 at 10 mm in all datasets. The median geodesic displacement of landmarks matched within 15 mm ranged from 1.36 to 1.68 mm, with 95th-percentile displacements of 4.85–6.84 mm. The influence of repositioning was assessed using the repeated acquisitions in OASIS-1. Between-session acquisitions showed greater changes in head position than consecutive within-session acquisitions, with a mean paired increase of 0.49° in rotation (95% CI: 0.15–0.95°) and 0.37 mm in translation (95% CI: 0.13–0.67 mm; Fig. 2b; Supplementary Table S2) after the anterior commissure–posterior commissure alignment. However, residual white-surface distance after rigid alignment differed by only −0.001 mm (95% CI: −0.016 to 0.015 mm). The 5-mm 3HG matching rate was 0.874 under both conditions, with a mean paired difference of 0.0001 (95% CI: −0.0019 to 0.0021). Similar results were obtained at the more restrictive thresholds of 1 and 2 mm (Supplementary Table S2). Regional matching reliability varied across the cortex (Fig. 2c). In HCP-YA Retest, empirical-Bayes estimates ranged from 0.572 to 0.942 across Desikan–Killiany regions. Lower matching rates were observed in the insula, orbitofrontal cortex, anterior cingulate, and several medial and ventral temporal regions. Higher rates were found in the pars triangularis, precentral, supramarginal, inferior parietal, and superior frontal regions. These regional differences showed similar spatial patterns across datasets, with Spearman correlations of 0.64–0.79 between HCP-YA Retest, Kirby21, and OASIS-1 (Fig. 2d). Agreement between the OASIS-1 within- and between-session regional estimates was particularly high (*ρ* = 0.99). For comparison, as shown in Fig 2e, two non-overlapping groups of 20 HCP-YA Retest participants showed a median split-half correlation of 0.74 (2.5th–97.5th percentiles: 0.64–0.82). Comparable regional patterns were obtained using the finer Destrieux parcellation (Supplementary Fig. S1), and region-specific estimates are reported in Supplementary Table S9.

**Fig 1.**
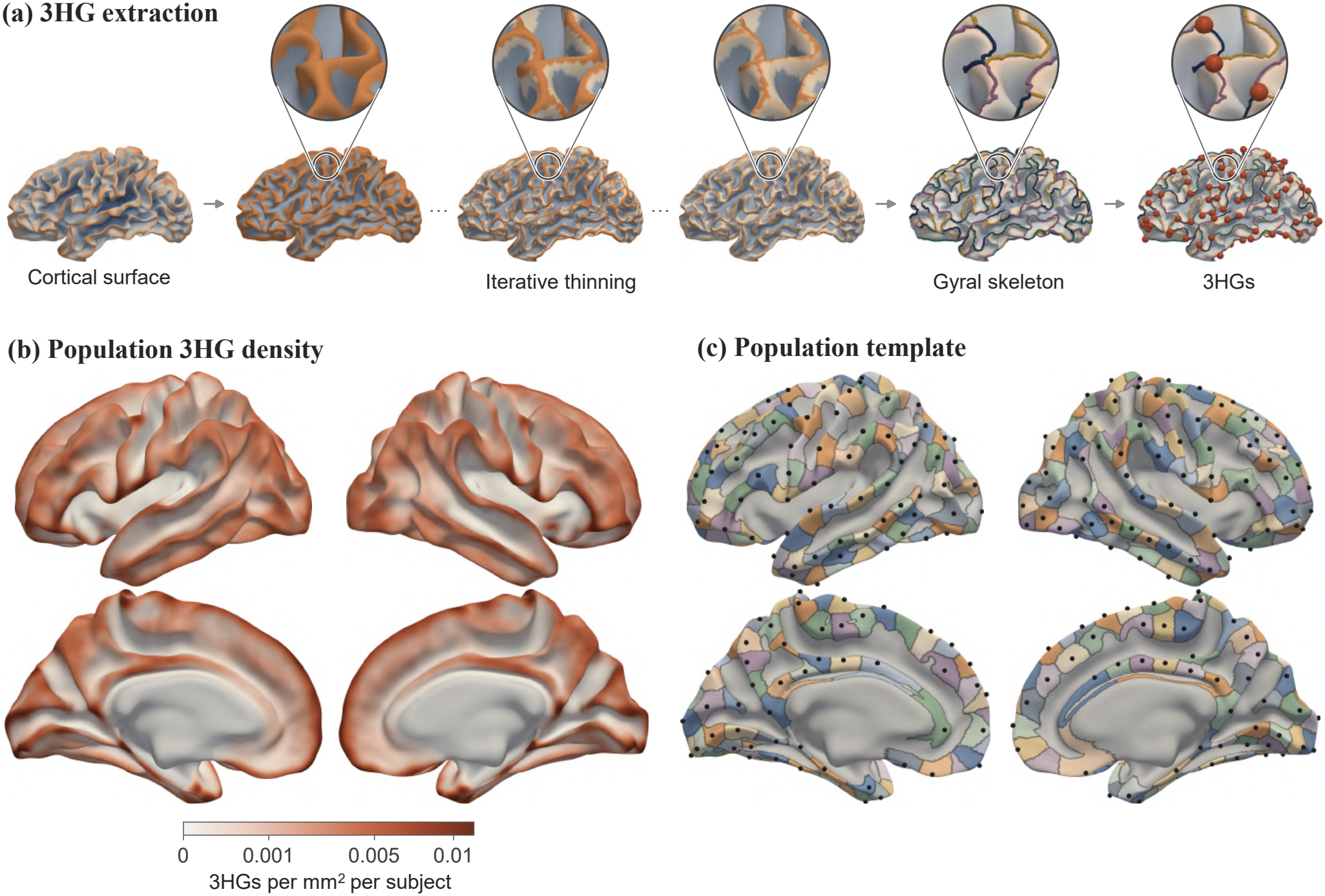
Individual three-hinge gyri and population-level representations. (a) Main steps of 3HG extraction, from the reconstructed white matter surface through identification of gyral crowns and extraction of the gyral skeleton to detection of 3HGs at skeleton junctions. The enlarged view shows the local skeleton and detected 3HGs. (b) Population 3HG density estimated from 1,027 HCP-YA participants, displayed on the cortical surface. (c) Population template derived from the density distribution, showing template seeds and the corresponding spatial partitions.

**Fig 2.**
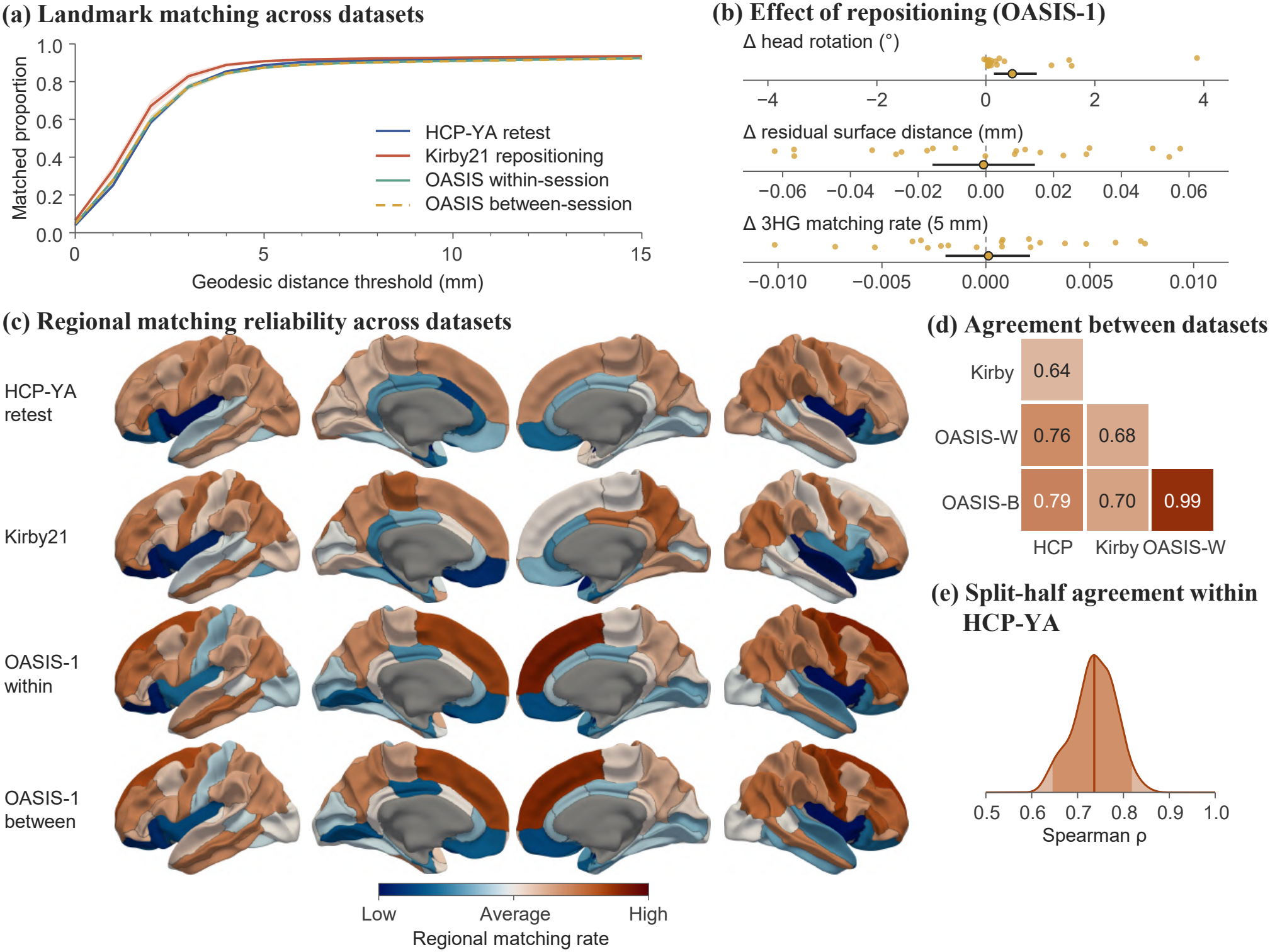
Test–retest reliability of individual three-hinge gyri. (a) Proportion of one-to-one matched 3HGs as a function of geodesic distance threshold in HCP-YA Retest, Kirby21, and OASIS-1. OASIS-1 includes both within-session and between-session comparisons. (b) Subject-level differences between OASIS-1 acquisition conditions (between-session minus within-session) in head rotation, residual white-surface distance after rigid alignment, and 3HG matching rate at 5 mm. Small markers represent individual participants; larger markers and horizontal intervals indicate the mean difference and its 95% bootstrap confidence interval. (c) Regional 3HG matching reliability at 5 mm across datasets and acquisition conditions, estimated using a beta-binomial empirical-Bayes model with the Desikan–Killiany parcellation. Regional estimates were centered on the condition-specific mean and standardized by their between-region standard deviation, with a common color scale of *±*2.5 standard deviations. Warmer and cooler colors indicate higher and lower reliability, respectively, relative to the condition-specific mean. Regions without detected landmarks and the medial wall are shown in dark gray. (d) Agreement of regional 3HG matching reliability across datasets. The matrix shows Spearman correlations between empirical-Bayes regional matching estimates from HCP-YA Retest, Kirby21, and OASIS-1 within- and between-session comparisons. (e) The plot shows the distribution of regional correlations obtained from 200 random splits of HCP-YA Retest participants into two non-overlapping groups of 20 (median *ρ* = 0.74, 2.5th–97.5th percentiles: 0.65–0.82).

**Table 2.** Test–retest correspondence of individual three-hinge gyri. Matching rates are reported as mean *±* SD across participants. Localization errors were calculated from landmark pairs matched within 15 mm.

|  |  |  |  | **Matching rate** |  |  | **Displacement (mm)** |  |
| **Dataset** | **Condition** | **Hemi.** | **N** | **@ 3 mm** | **@ 5 mm** | **@ 10 mm** | **Median** | **P95** |
|---|---|---|---|---|---|---|---|---|
| HCP-YA Retest | Between-session | LH | 44 | 0.771 ± 0.049 | 0.886 ± 0.029 | 0.918 ± 0.021 | 1.67 | 6.64 |
| HCP-YA Retest | Between-session | RH | 44 | 0.775 ± 0.050 | 0.888 ± 0.025 | 0.920 ± 0.018 | 1.68 | 6.29 |
| Kirby21 | Between-visit | LH | 21 | 0.839 ± 0.060 | 0.908 ± 0.030 | 0.928 ± 0.021 | 1.36 | 5.16 |
| Kirby21 | Between-visit | RH | 21 | 0.818 ± 0.062 | 0.909 ± 0.026 | 0.927 ± 0.023 | 1.47 | 4.85 |
| OASIS-1 | Within-session | LH | 20 | 0.766 ± 0.046 | 0.872 ± 0.029 | 0.909 ± 0.017 | 1.61 | 6.78 |
| OASIS-1 | Within-session | RH | 20 | 0.779 ± 0.048 | 0.877 ± 0.020 | 0.911 ± 0.011 | 1.59 | 6.72 |
| OASIS-1 | Between-session | LH | 20 | 0.766 ± 0.043 | 0.872 ± 0.026 | 0.907 ± 0.015 | 1.60 | 6.77 |
| OASIS-1 | Between-session | RH | 20 | 0.778 ± 0.044 | 0.877 ± 0.020 | 0.909 ± 0.013 | 1.57 | 6.84 |

### 3.2 Individual specificity of 3HG distributions

Individual 3HG maps showed greater spatial similarity between repeated acquisitions of the same participant than between different participants (Fig. 3a,b). In HCP-YA Retest, mean within-subject correlations were 0.709 and 0.713 in the left and right hemispheres, respectively, compared with between-subject correlations of 0.125 and 0.123 (Table 3). The resulting individual-specificity differences (Δ*S*) were 0.584 (95% CI: 0.574–0.592) and 0.590 (95% CI: 0.577–0.601). Corresponding differences were 0.605 and 0.583 in Kirby21, and 0.544 and 0.548 in OASIS-1. In all three datasets, within-subject similarity exceeded the maximum between-subject similarity for every participant, yielding 100% identification accuracy in both hemispheres (Fig. 3c; Table 3). We compared 3HG maps with sulcal depth, mean curvature, and gyral skeleton representations to examine their individual specificity relative to other cortical folding measures (Fig. 3d). In HCP-YA Retest, sulcal depth showed high within-subject similarity (0.974) but also substantial between-subject similarity (0.628), yielding Δ*S* = 0.346. Mean curvature and gyral skeleton maps showed specificity differences of 0.646 and 0.575, respectively, compared with 0.587 for 3HG maps. After adjusting 3HG maps for these folding measures, within-subject similarity was 0.649 and between-subject similarity was 0.053, yielding Δ*S* = 0.595. Folding-adjusted 3HG maps also retained individual specificity in Kirby21 (Δ*S* = 0.625) and OASIS-1 (Δ*S* = 0.572), with 100% identification accuracy across all three datasets (Supplementary Table S3). We further examined 3HG similarity in 19 monozygotic twin pairs from HCP-YA Retest (Supplementary Fig. S2). Mean co-twin similarity was 0.167, compared with 0.122 between unrelated participants and 0.710 between repeated acquisitions of the same individual. This ordering was observed in all 19 twin pairs. After adjusting 3HG maps for sulcal depth, mean curvature, and gyral skeleton geometry, co-twin similarity was 0.081, compared with 0.052 between unrelated individuals and 0.647 within individuals. Relative co-twin similarity was 0.08 for the original 3HG maps and 0.05 for the folding-adjusted maps, compared with 0.13–0.27 for the other cortical folding measures. The influence of cortical surface reconstruction was examined using FreeSurfer, CIVET, and BrainSuite (Supplementary Figs. S3–S4; Supplementary Table S10). Within-pipeline test–retest matching rates were similar across the three reconstruction methods (0.878–0.885 at 5 mm), as were individual-specificity differences (Δ*S* = 0.558–0.566). Cross-pipeline landmark correspondence was lower even when the same MRI acquisition was used, with matching rates of 0.817 for FreeSurfer–BrainSuite, 0.737 for FreeSurfer–CIVET, and 0.684 for CIVET–BrainSuite. When maps from different pipelines and independent acquisitions were compared, individual specificity was also lower than within-pipeline estimates, with Δ*S* values of 0.457, 0.360, and 0.315 for the corresponding pipeline pairs. We further examined the sensitivity of 3HG measurements to the extraction parameters (Supplementary Fig. S5 and Table S11). Across the 12 parameter settings, the 5-mm test–retest matching rate ranged from 0.879 to 0.892, and individual specificity (Δ*S*) ranged from 0.573 to 0.595. The largest changes were associated with missing-branch recovery. Reducing the branch-length criterion from 6 to 4 edges increased the number of detected 3HGs by 7.2–7.6 per hemisphere, while decreasing matching rates by 0.007–0.009 and Δ*S* by 0.011. Increasing the criterion to 8 edges reduced the number of landmarks by 3.6–3.8 per hemisphere and slightly increased both reliability measures. Increasing the junction-merging distance from 4 to 5 edges also reduced matching and individual specificity, particularly in the right hemisphere. The remaining parameter changes produced smaller differences, and correspondence with the default extraction ranged from 0.973 to 1.000.

**Table 3.**
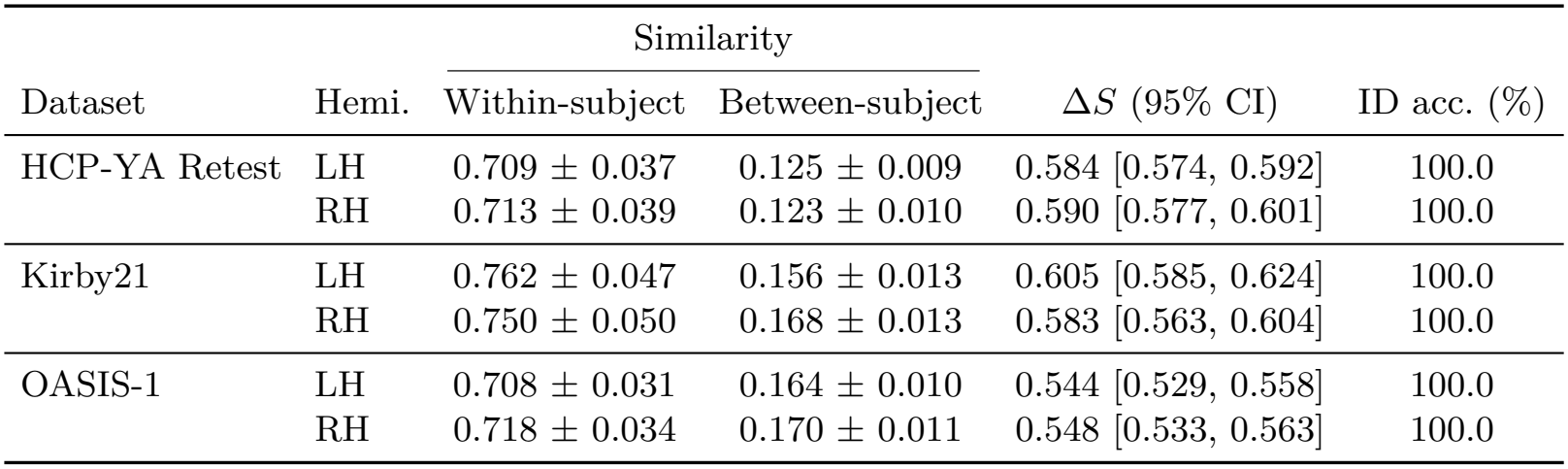
Individual specificity of three-hinge gyral configurations. Within-subject similarity is the spatial correlation between the 3HG maps of the two acquisitions of the same participant, and between-subject similarity is the mean correlation with the second acquisitions of all other participants. Both are given as mean *±* SD across participants. Δ*S* is their difference, with 95% bootstrap confidence intervals obtained by resampling families for HCP-YA and participants for Kirby21 and OASIS-1. ID acc. is the percentage of participants whose first acquisition was most similar to their own second acquisition, averaged over both directions. For OASIS-1, similarities were averaged over all MR1 × MR2 acquisition pairs. LH, left hemisphere. RH, right hemisphere.

|  |  | Similarity |  |  |  |
| Dataset | Hemi. | Within-subject | Between-subject | Δ*S* (95% CI) | ID acc. (%) |
|---|---|---|---|---|---|
| HCP-YA Retest | LH | 0.709 ± 0.037 | 0.125 ± 0.009 | 0.584 [0.574, 0.592] | 100.0 |
|  | RH | 0.713 ± 0.039 | 0.123 ± 0.010 | 0.590 [0.577, 0.601] | 100.0 |
| Kirby21 | LH | 0.762 ± 0.047 | 0.156 ± 0.013 | 0.605 [0.585, 0.624] | 100.0 |
|  | RH | 0.750 ± 0.050 | 0.168 ± 0.013 | 0.583 [0.563, 0.604] | 100.0 |
| OASIS-1 | LH | 0.708 ± 0.031 | 0.164 ± 0.010 | 0.544 [0.529, 0.558] | 100.0 |
|  | RH | 0.718 ± 0.034 | 0.170 ± 0.011 | 0.548 [0.533, 0.563] | 100.0 |

**Fig 3.**
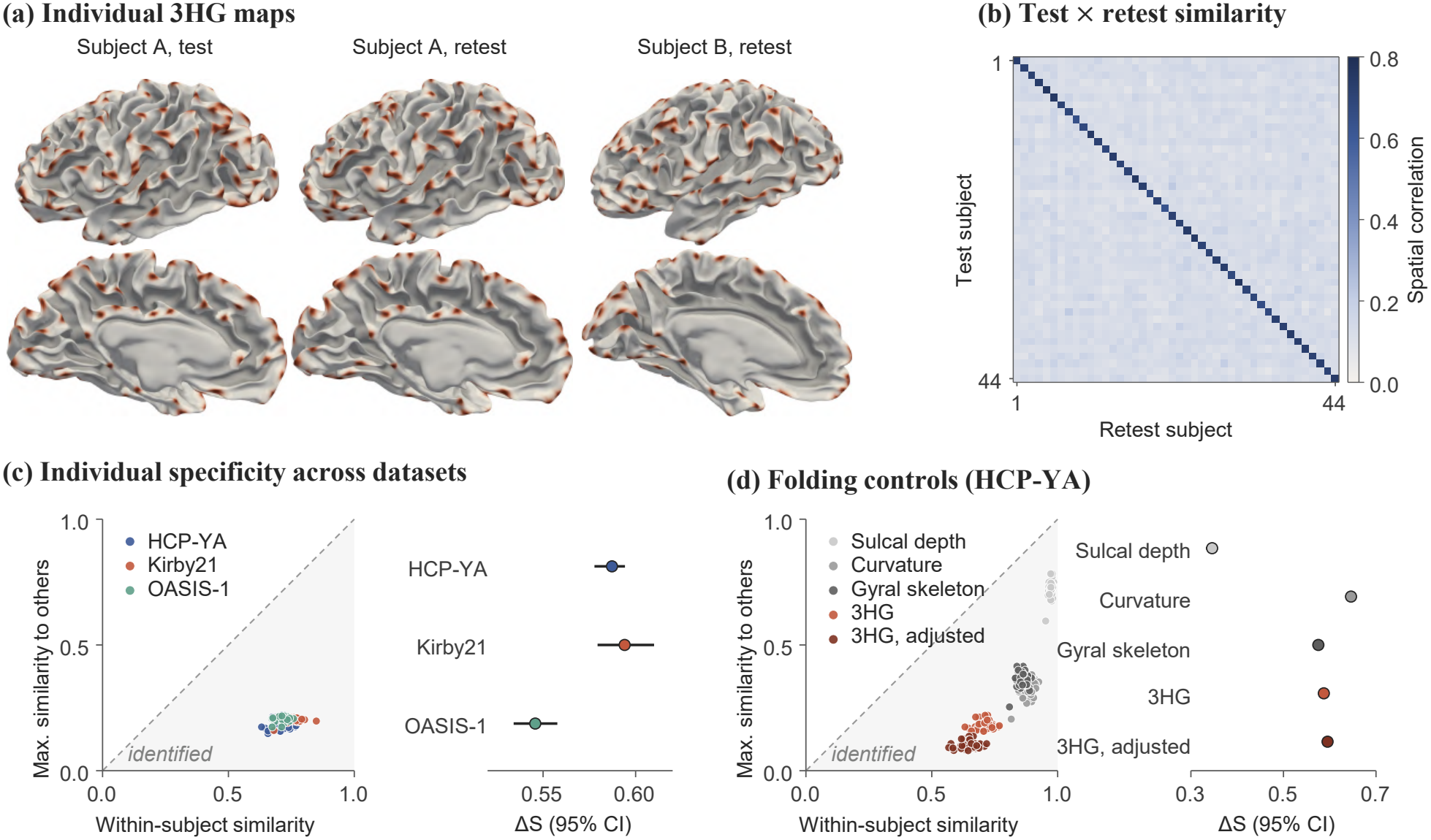
Individual specificity of three-hinge gyral configurations. (a) Individual 3HG maps from the test and retest acquisitions of participant A and the retest acquisition of participant B, shown on lateral and medial views of the left hemisphere. The test map of participant A correlates more strongly with that participant’s retest map (*r* = 0.73) than with participant B’s map (*r* = 0.14).(b) Test–retest similarity matrix for 44 HCP-YA participants. Each entry represents the spatial Pearson correlation between 3HG maps from the corresponding test and retest acquisitions; diagonal entries correspond to repeated acquisitions of the same participant. (c) Individual specificity across HCP-YA Retest, Kirby21, and OASIS-1. The left plot compares each participant’s within-subject similarity with their maximum between-subject similarity. Points below the identity line indicate participants whose repeated acquisition was more similar to their own than to any other participant’s acquisition. The right plot shows the mean individual specificity (Δ*S*), defined using the mean rather than maximum between-subject similarity, with 95% bootstrap confidence intervals. (d) Corresponding analyses for sulcal depth, mean curvature, gyral skeleton, 3HG, and folding-adjusted 3HG maps in HCP-YA Retest. Folding-adjusted maps were obtained by regressing 3HG maps on the three folding measures. Confidence intervals were obtained by resampling families for HCP-YA and participants for Kirby21 and OASIS-1.

### 3.3 Reproducibility of population 3HG distributions and templates

Population 3HG density maps showed high spatial agreement between repeated acquisitions (Fig. 4a). In HCP-YA Retest, the test and retest density maps were correlated at *r* = 0.954 in both hemispheres, with family-jackknife 95% confidence intervals of 0.947–0.960 and 0.950–0.957 for the left and right hemispheres, respectively (Table 4). The mean absolute difference was 0.45 × 10^−3^ 3HGs mm^−2^ per participant in both hemispheres. High spatial correlations were also observed in Kirby21 (*r* = 0.939–0.942) and OASIS-1 (*r* = 0.930–0.935), with similar agreement between within- and between-session acquisitions in OASIS-1. Population templates were independently constructed from the acquisition-specific density maps. In HCP-YA Retest, the test and retest templates contained 191 and 188 seeds in the left hemisphere, and 186 and 191 in the right hemisphere, respectively. At a 5-mm geodesic threshold, one-to-one seed matching rates were 0.739 and 0.695 for the left and right hemispheres, with median displacements of 1.88 and 1.92 mm (Table 4). Agreement between the corresponding cortical partitions, measured by the adjusted Rand index (ARI), was 0.652 and 0.615. The spatial distribution of partition agreement is shown in Fig. 4c. Corresponding zones accounted for 61.4% of the gyral crown domain in the left hemisphere and 55.3% in the right hemisphere, whereas non-corresponding zones accounted for only 5.5% and 4.2%. The remaining 33.2% and 40.5% belonged to zones without matched seeds, indicating that most partition disagreement was associated with unmatched template landmarks rather than differences in the assignment of corresponding zones. Comparable template reproducibility was observed in Kirby21 (seed matching: 0.733–0.756; ARI: 0.655–0.671) and OASIS-1 (seed matching: 0.751–0.804; ARI: 0.679–0.713). For comparison, the reference template constructed from 1,027 HCP-YA participants contained 142 seeds in the left hemisphere and 141 in the right hemisphere (Fig. 1c).

**Table 4.** Reproducibility of population three-hinge gyral density and templates. Population densities and templates were built separately from the two acquisitions of the same participants. Density agreement is given by the Pearson correlation *r* and the mean absolute error (MAE, in 10^−3^ 3HGs per mm^2^ per participant), with 95% jackknife confidence intervals obtained by leaving out one family at a time for HCP-YA and one participant at a time for Kirby21 and OASIS-1. Seeds is the number of seeds in the two templates. Seeds were matched one-to-one within 5 mm, and matching is the proportion of seeds with a counterpart in the other template. Displacement is the median geodesic distance between matched seeds. ARI is the adjusted Rand index between the two template partitions. Template metrics are full-sample point estimates.

|  |  | Density |  | Template |  |  |  |
| Dataset | Hemi. | *r* [95% CI] | MAE [95% CI] | Seeds | Matching | Displ. (mm) | ARI |
|---|---|---|---|---|---|---|---|
| HCP-YA Retest | LH | 0.954 [0.947, 0.960] | 0.45 [0.42, 0.48] | 191/188 | 0.739 | 1.88 | 0.652 |
|  | RH | 0.954 [0.950, 0.957] | 0.45 [0.42, 0.47] | 186/191 | 0.695 | 1.92 | 0.615 |
| Kirby21 | LH | 0.939 [0.931, 0.946] | 0.56 [0.52, 0.59] | 187/184 | 0.733 | 1.75 | 0.655 |
|  | RH | 0.942 [0.932, 0.950] | 0.56 [0.52, 0.60] | 195/191 | 0.756 | 1.60 | 0.671 |
| OASIS-1, within session | LH | 0.935 [0.925, 0.943] | 0.61 [0.56, 0.65] | 196/193 | 0.751 | 1.59 | 0.685 |
|  | RH | 0.935 [0.927, 0.942] | 0.61 [0.58, 0.65] | 193/190 | 0.794 | 1.68 | 0.713 |
| OASIS-1, between session | LH | 0.930 [0.919, 0.939] | 0.61 [0.57, 0.65] | 196/197 | 0.804 | 1.80 | 0.679 |
|  | RH | 0.931 [0.919, 0.941] | 0.62 [0.58, 0.67] | 193/192 | 0.769 | 1.82 | 0.681 |

**Fig 4.**
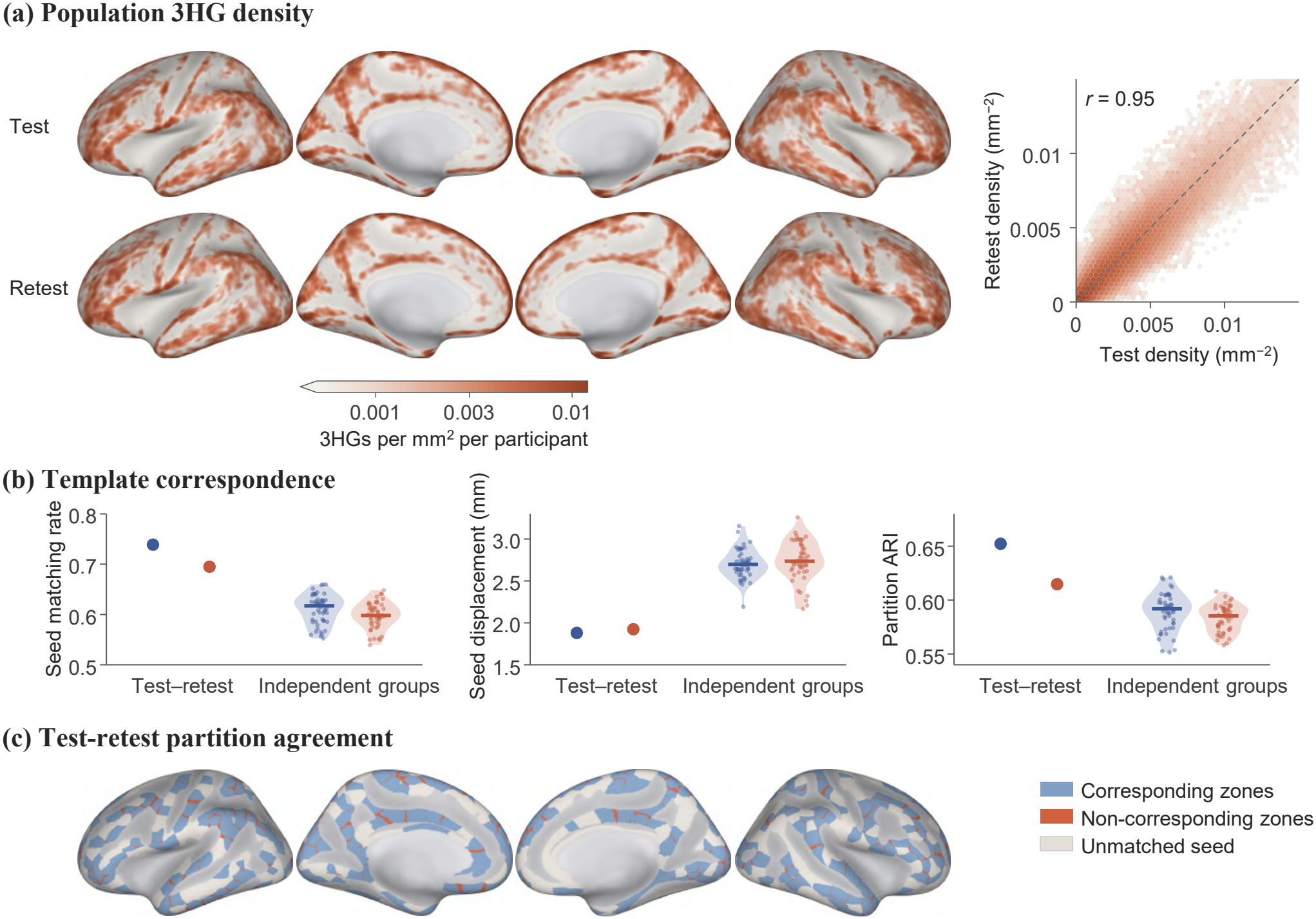
Reproducibility of population three-hinge gyral organization. Population representations were independently constructed from the test and retest acquisitions of 44 HCP-YA participants. (a) Population 3HG density maps from the two acquisitions, displayed using a common colour scale. The scatter plot shows the correspondence between test and retest density values across cortical vertices, with spatial Pearson correlation (*r*). (b) Template correspondence between repeated acquisitions of the same participants (test–retest) and between two independent groups of 44 participants. Seed matching rates were calculated using one-to-one matching within a 5-mm geodesic distance, seed displacement was measured as the median distance between matched seeds, and partition agreement was quantified using the adjusted Rand index (ARI). Blue and orange indicate the left and right hemispheres, respectively. Points represent the full-sample test–retest estimates, whereas violin plots show the distributions obtained from 50 random splits into independent participant groups, with individual estimates indicated by smaller points. (c) Spatial agreement between the corresponding template partitions, distinguishing vertices assigned to corresponding zones, non-corresponding zones, and zones without matched seeds.

We further compared template correspondence between repeated acquisitions of the same participants and independent participant groups of equal size (Fig. 4b). Across 50 random splits of non-overlapping groups of 44 HCP-YA participants, mean seed matching rates were 0.610 and 0.598 in the left and right hemispheres, respectively, compared with 0.739 and 0.695 between repeated acquisitions. Median seed displacement was greater between independent groups (2.70–2.74 mm) than between repeated acquisitions (1.88–1.92 mm). Partition agreement was also lower between independent groups (ARI = 0.589 and 0.583) than between repeated acquisitions (ARI = 0.652 and 0.615; Supplementary Table S4). None of the 50 independent-group splits reached the corresponding test–retest estimates for seed matching or partition agreement. The sensitivity of template reproducibility to participant sampling was assessed using 50 random subsets retaining 80% of each dataset (Supplementary Table S6). In HCP-YA Retest, left-hemisphere seed matching ranged from 0.681 to 0.772 across subsets, compared with 0.739 in the full sample. Partition ARI ranged from 0.609 to 0.671, compared with the full-sample value of 0.652. Family-level subsampling yielded similar results, with median left-hemisphere seed matching of 0.739 and median partition ARI of 0.643 (Supplementary Table S8).

### 3.4 Effects of sample size and family structure

The number of template seeds decreased with increasing sample size (Fig. 5a). Templates constructed from groups of 20 participants contained approximately 201–204 seeds per hemisphere, compared with 149–152 seeds at *n* = 500. The reference template constructed from all 1,027 HCP-YA participants contained 142 left-hemisphere and 141 right-hemisphere seeds. Template reproducibility improved with sample size (Fig. 5b,c). At *n* = 20, mean seed matching rates between independent groups were 0.547 and 0.531 in the left and right hemispheres, respectively. These increased to 0.769 and 0.755 at *n* = 500, while median displacement between matched seeds decreased from 2.96–3.05 mm to 1.56–1.68 mm (Supplementary Table S7). Partition agreement showed a similar trend, with mean adjusted Rand indices increasing from 0.557 and 0.548 to 0.718 and 0.699 over the same sample-size range. Population density maps reached high spatial agreement at smaller sample sizes. Correlations between independent groups increased from approximately 0.74 at *n* = 20 to 0.92 at *n* = 80 and 0.96 at *n* = 160, reaching 0.99 at *n* = 500 (Supplementary Table S7). In contrast, seed matching and partition agreement continued to improve over the full range of sample sizes examined (Fig. 5b,c). The sample-size analysis was repeated using family-disjoint groups to account for related participants in HCP-YA. Seed matching and partition agreement followed similar trends under both sampling schemes. At *n* = 500, hemisphere-averaged seed matching was 0.764 with family-disjoint sampling and 0.762 with participant-level sampling, while partition ARI was 0.714 and 0.708, respectively (Supplementary Table S8).

**Fig 5.**
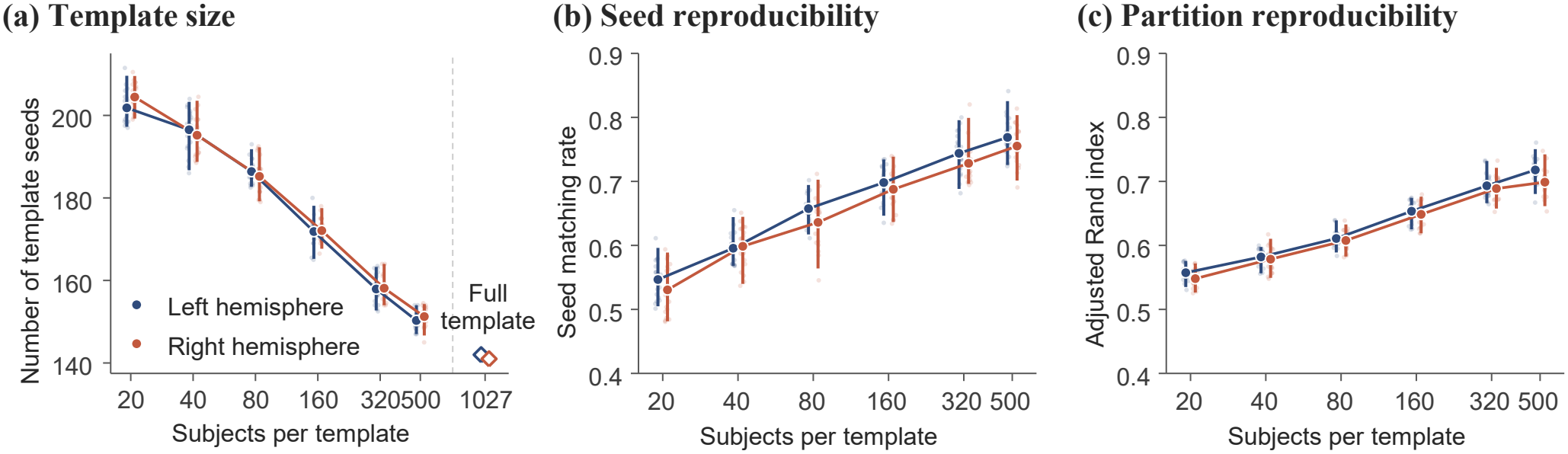
Sample-size dependence of population template reproducibility. Population templates were independently constructed from two non-overlapping groups of HCP-YA participants, with 20 random splits at each sample size (n = 20, 40, 80, 160, 320, and 500 participants per group). (a) Number of template seeds as a function of sample size. The template constructed from all 1,027 HCP-YA participants is shown separately as a reference. (b) One-to-one seed matching rate between independently constructed templates. (c) Agreement between template partitions, measured by the adjusted Rand index (ARI). Small markers represent individual random splits, while larger markers and connecting lines indicate the mean at each sample size. Vertical intervals show the 2.5th–97.5th percentile ranges across splits. Blue and orange indicate the left and right hemispheres, respectively.

## 4 Discussion

Our results show that three-hinge gyri can be consistently identified across repeated MRI acquisitions, while retaining substantial differences in their spatial distribution between individuals. Landmark correspondence was high across three independent datasets, although reliability varied across cortical regions. Individual differences in 3HG distributions remained evident after adjustment for sulcal depth, mean curvature, and gyral skeleton geometry. At the population level, density maps were highly consistent between acquisitions, but the correspondence of template seeds and cortical partitions was less stable and depended on sample size and participant composition.

### 4.1 Regional reliability of three-hinge gyral landmarks

The high test–retest correspondence of 3HGs across three independent datasets indicates that individual gyral junctions can be localized consistently from repeated structural MRI. However, reliability varied across the cortical surface, with relatively high correspondence in several frontal and parietal regions and lower correspondence in the insula, orbitofrontal cortex, and parts of the medial and ventral cortex. Similar regional patterns were observed across datasets, suggesting a possible contribution from local gyral morphology. Unlike landmarks defined by geometric extrema, 3HGs depend on the continuity and branching relationships of surrounding gyral crests. Junctions formed by prominent and well-defined branches may be relatively insensitive to small changes in surface geometry, whereas less distinct branches may be identified inconsistently across acquisitions. In particular, the loss or displacement of a short gyral branch can alter the connectivity of the extracted skeleton and consequently the location or even the presence of a three-hinge junction. The low reliability observed in the insula may be related to its distinctive folding anatomy. Anatomical and MRI studies have documented substantial variation in the number and morphology of insular gyri, particularly the middle short, accessory, and posterior long gyri [48]. The prominence of these structures also varies considerably across individuals, and some gyri are less consistently distinguishable on MRI than others [49]. Such variation may affect the continuity of the extracted gyral skeleton and the identification of local branch junctions. The insula’s position deep within the lateral sulcus may further complicate surface reconstruction and anatomical alignment. Related findings have been reported for sulcal pits, whose reliability decreases in shallow folds with small catchment basins [29]. These observations suggest that the anatomical prominence of local folding features may influence their reproducibility, although the relationship between gyral branch morphology and 3HG reliability has yet to be quantified.

The parameter sensitivity analysis showed that branch recovery and junction merging had a greater effect on 3HG measurements than the curvature thresholds used for gyral–sulcal refinement. Relaxing the missing-branch recovery criterion increased the number of identified junctions but slightly reduced their test–retest correspondence and individual specificity. A more restrictive criterion produced the opposite pattern, consistent with the possibility that some junctions associated with shorter gyral branches are less reliably identified across acquisitions. Increasing the junction-merging distance also reduced correspondence, particularly in the right hemisphere, despite producing fewer landmarks. Thus, reducing the number of junctions does not necessarily improve reliability. Nevertheless, the changes in matching rate and individual specificity remained relatively small across the parameter settings examined.

Differences in image processing also contributed to landmark variability. In OASIS-1, head repositioning between sessions produced measurable changes in acquisition geometry without a corresponding detectable reduction in 3HG matching after surface processing and registration. By contrast, the correspondence between landmarks extracted using different reconstruction pipelines was lower than that obtained from repeated scans processed with the same pipeline. Similar effects of surface extraction have been reported for sulcal pits [29], and comparisons of surface-based morphometry pipelines have discussed differences arising from cortical surface reconstruction and alignment [50, 51]. These findings are consistent with the sensitivity of 3HG extraction to local changes in reconstructed gyral geometry. Although FreeSurfer, CIVET, and BrainSuite produced comparable within-pipeline reliability, differences in their reconstructed surfaces and registration procedures affected the correspondence of individual landmarks. Consistent processing therefore remains important when 3HGs are used for precise anatomical comparisons across scans or cohorts.

### 4.2 Individual variability in three-hinge gyral organization

The spatial distribution of 3HGs was highly individual, with substantially greater similarity between repeated acquisitions of the same participant than between different participants. Previous studies have demonstrated the individual specificity of brain morphology using shape-based representations [31] and cortical folding measures such as sulcal depth and curvature [32]. Our findings extend these observations to the locations of individual gyral junctions. Although 3HGs represent only a sparse set of landmarks along the gyral crest network, their spatial distributions were sufficiently consistent to identify all participants across repeated scans. The same identification accuracy was achieved using conventional folding measures, indicating that individual specificity is not unique to 3HGs. Rather, the results show that the local arrangement of gyral junctions is a reproducible component of individual cortical morphology.

The persistence of this individual specificity after folding adjustment is particularly interesting. Sulcal depth and mean curvature describe continuous variations in surface geometry, while the gyral skeleton captures the location and course of gyral crests. The spatial distribution of 3HGs is determined by the junctions formed where these crests converge. After adjusting for the linear contributions of sulcal depth, curvature, and gyral skeleton maps, the difference between within-subject and between-subject similarity remained largely unchanged. In HCP-YA Retest, within-subject correlation decreased from 0.711 to 0.649, while between-subject correlation decreased from 0.124 to 0.053. Thus, the adjustment removed a greater proportion of the spatial similarity shared between individuals while preserving much of the reproducible variation within individuals. One possible explanation is that individual differences in the precise placement of gyral junctions are not fully represented by broader variations in sulcal and gyral geometry. The branching relationships among neighboring gyral crests may differ even where their overall spatial arrangement is similar. Since the adjustment accounts only for linear associations with the selected folding measures, these results do not imply that 3HG locations are independent of the underlying cortical geometry.

The monozygotic twin analysis further illustrates the individual variability of gyral junction locations. Previous studies have shown that cortical folding patterns can distinguish monozygotic twins [32], while genetic influences on cortical morphology vary across anatomical features and spatial scales [30, 52]. In our study, the mean similarity between co-twins was 0.167, only modestly higher than that between unrelated participants (0.122), and substantially lower than the similarity between repeated scans of the same individual (0.710). This ordering was observed in all 19 twin pairs and persisted after folding adjustment. Compared with sulcal depth, curvature, and gyral skeleton maps, 3HG distributions also showed a smaller relative increase in similarity between co-twins and unrelated individuals. The comparatively weak co-twin resemblance may reflect greater individual variation in the precise locations of gyral junctions than in broader aspects of cortical folding. This interpretation is compatible with previous evidence that genetic influences on cortical morphology differ with anatomical scale [52], although the present comparison does not distinguish developmental influences from measurement-related variation or provide an estimate of 3HG heritability.

### 4.3 Population distributions and template stability

Previous studies have reported recurring regional concentrations of 3HGs across individuals [13], similar to the population-level spatial patterns described for sulcal pits and gyral peaks [5, 6, 9]. Our results show that these regional distributions are reproducible across repeated MRI acquisitions. Population density maps from the three test–retest datasets showed spatial correlations of 0.93–0.95, despite differences in the locations of individual landmarks. Such agreement is consistent with the presence of recurring regional patterns of gyral branching across individuals, even though the precise locations of individual junctions vary.

The reproducibility of population density maps did not extend to the same degree to the anatomical templates derived from them. In HCP-YA Retest, approximately 70% of template seeds were matched between acquisitions, while the resulting cortical partitions showed moderate agreement. Most partition differences were associated with regions whose seeds were unmatched, rather than disagreements in the assignment of vertices to regions with corresponding seeds. This difference between density maps and discrete templates is likely related to the identification of local density maxima. Although the overall distribution may remain similar, relatively small changes in density can alter the location or prominence of individual peaks, particularly where adjacent maxima are poorly separated. Some peaks may disappear or divide into multiple maxima, changing the number of template seeds and the extent of their associated regions. Similar challenges have been recognized in sulcal pit atlas construction, where population density maps have been used to define anatomical clusters, but the correspondence between these clusters and individual sulcal structures is not always straightforward [6, 7].

The sample-size analysis further showed that the stability of population density maps and discrete templates improved at different rates. Density correlations between independent groups increased rapidly with sample size, reaching approximately 0.96 with 160 participants per group, whereas seed correspondence remained below 0.70 and partition agreement was more moderate. Increasing sample size also reduced the number of detected template seeds, from approximately 200 in smaller samples toward the 142 seeds identified in the full HCP-YA reference template for the left hemisphere. This pattern is consistent with the presence of additional local maxima in density maps estimated from smaller populations. As more individuals contribute to the density estimate, fluctuations associated with particular participants may be reduced, producing a more consistent set of prominent density peaks. Nevertheless, seed correspondence and partition agreement continued to improve even at the largest sample sizes examined, indicating that discrete template organization remains more sensitive to sampling than the underlying population density distribution.

The composition of the population also influenced template reproducibility. Templates constructed from repeated acquisitions of the same participants showed higher seed correspondence and partition agreement, together with smaller seed displacements, than templates constructed from independent participant groups of comparable size (Fig. 4b). In HCP-YA, for example, left-hemisphere seed correspondence was 0.74 between repeated acquisitions but averaged 0.61 between independent groups. These differences indicate that variation in template organization reflects not only measurement variability across MRI acquisitions but also anatomical differences among the individuals contributing to the population estimate. Population density maps provide reproducible descriptions of regional 3HG occurrence, whereas the precise locations of template seeds and the boundaries of their associated cortical regions are more sensitive to participant composition. A common template derived from a sufficiently large reference population may therefore be preferable when consistent anatomical subdivisions are required across independent cohorts.

### 4.4 Limitations and future directions

The present study included three test–retest cohorts with different acquisition protocols, but the sample sizes were relatively small and the participants were predominantly healthy adults. The reliability of 3HGs in developing, aging, and pathological cortices requires further investigation. The cross-pipeline analyses also showed that individual landmark locations depend partly on surface processing, emphasizing the need for consistent reconstruction and registration procedures. Finally, the sample-size analyses were conducted in HCP-YA, and the reproducibility of population templates should be examined in larger cohorts with more diverse cortical morphology.

## Data Availability

All MRI datasets analyzed in this study are publicly available through established neuroimaging repositories. HCP Young Adult (HCP-YA) and HCP-YA Retest data are available through the Human Connectome Project at https://www.humanconnectome.org/study/hcp-young-adult. The Kirby21 test–retest dataset is available through the Neuroimaging Informatics Tools and Resources Clearinghouse (NITRC) at https://www.nitrc.org/projects/multimodal/. The OASIS-1 dataset, including its test–retest reliability subset, is available through the Open Access Series of Imaging Studies at https://sites.wustl.edu/oasisbrains/home/oasis-1/.

## Code Availability

The source code and implementation used in this study are publicly available at https://github.com/m1nhengChen/CLEAT.

## Author Contributions

**M.C**.: Conceptualization, Methodology, Validation, Formal analysis, Investigation, Data Curation, Writing - Original Draft, Visualization, Writing - Review & Editing; **T.C**.: Methodology, Data Curation, Writing - Review & Editing; **J.C**.: Data Curation, Writing - Review & Editing; **X.D**.: Data Curation, Writing - Review & Editing; **T.L**.: Supervision, Writing - Review & Editing; **G.L**.: Writing - Review & Editing, Supervision, Funding acquisition. **D.Z**.: Resources, Writing - Review & Editing, Supervision, Funding acquisition;

## Acknowledgements

The authors thank the participants and research teams of the Human Connectome Project, OASIS-1, and Kirby21 for making their neuroimaging data available. Human Connectome Project data were provided in part by the WU-Minn Consortium (Principal Investigators: David Van Essen and Kamil Ugurbil; 1U54MH091657), with funding from the 16 NIH Institutes and Centers supporting the NIH Blueprint for Neuroscience Research and from the McDonnell Center for Systems Neuroscience at Washington University. Data were also provided by OASIS-1: Cross-Sectional (Principal Investigators: D. Marcus, R. Buckner, J. Csernansky, and J. Morris; P50 AG05681, P01 AG03991, P01 AG026276, R01 AG021910, P20 MH071616, and U24 RR021382). The Kirby21 dataset was supported by NIH grants P41 RR15241, 1R01NS056307, and 1R21NS064534-01A109.

## Funding

This work was supported by the National Institutes of Health (R01AG075582, R01EB037388 and R01NS128534).

## Ethics Statement

This study was based on secondary analyses of existing neuroimaging data from the Human Connectome Project Young Adult (HCP-YA), Kirby21, and OASIS-1 datasets. All participants provided informed consent in accordance with the procedures approved by the respective institutional review boards of the original studies. No additional participant recruitment or MRI data acquisition was conducted for the present study.

## Declaration of Competing Interests

The authors have no conflicts of interest to report.

## Notes

### Competing Interest Statement

The authors have declared no competing interest.

