## Supplemental Materials for "Three-Hinge Gyri in the Human Cerebral Cortex: Test-Retest Reliability, Individual Specificity, and Population-Level Reproducibility"

[*]Correspondence: dajiang.zhu@uta.edu


#### S1 Supplementary Tables

Table S1: **Three-hinge gyral counts and test–retest reliability across datasets.** Counts are the number of 3HGs per hemisphere, given as mean ± SD across participants. ICC(A,1) is the single-measure, absolute-agreement intraclass correlation with 95% confidence intervals. For OASIS-1 within-session, the ICC was computed over the first three acquisitions of MR1. MAE is the mean absolute difference in count between acquisitions, and the relative difference is the MAE divided by the participant mean count. For OASIS-1 within-session, MAE and relative difference were averaged over all within-session acquisition pairs of both sessions. The HCP-YA template sample is shown as a reference. LH, left hemisphere. RH, right hemisphere.

| Dataset | Condition | Hemi. | Count | ICC [95% CI] | MAE | Rel. diff. (%) |
|---|---|---|---|---|---|---|
| HCP-YA template | Reference | LH | 138.3 ± 14.9 | — | — | — |
| | | RH | 139.0 ± 14.5 | — | — | — |
| HCP-YA Retest | Between-session | LH | 135.6 ± 14.1 | 0.95 [0.90, 0.97] | 3.8 | 2.7 |
| | | RH | 136.6 ± 15.0 | 0.94 [0.90, 0.97] | 4.1 | 3.0 |
| Kirby21 | Between-visit | LH | 140.3 ± 15.0 | 0.94 [0.85, 0.97] | 4.3 | 3.2 |
| | | RH | 140.0 ± 12.6 | 0.94 [0.87, 0.98] | 3.7 | 2.7 |
| OASIS-1 | Within-session | LH | 138.1 ± 11.8 | 0.86 [0.74, 0.94] | 5.0 | 3.7 |
| | | RH | 143.3 ± 9.9 | 0.75 [0.56, 0.88] | 5.5 | 3.9 |
| | Between-session | LH | 138.7 ± 12.2 | 0.87 [0.70, 0.95] | 5.1 | 3.7 |
| | | RH | 142.6 ± 10.3 | 0.85 [0.66, 0.94] | 4.8 | 3.4 |

Table S2: **Within- and between-session acquisition differences in OASIS-1.** Differences in image similarity, surface geometry, and 3HG correspondence are reported for within- and between-session acquisitions. Paired differences are calculated as between-session minus within-session values, with 95% bootstrap confidence intervals. Different-subject comparisons are included as a reference.

| Measure | Within-session | Between-session | Difference (between − within) [95% CI] | Different subjects |
| --- | --- | --- | --- | --- |
| Voxelwise image correlation (no registration) | 0.971 (0.955–0.986) | 0.675 (0.500–0.850) | — | — |
| 3HG matching rate, 1 mm | 0.277 | 0.278 | +0.0009 [-0.0041, +0.0059] | 0.028 |
| 3HG matching rate, 2 mm | 0.595 | 0.599 | +0.0039 [-0.0015, +0.0092] | 0.086 |
| 3HG matching rate, 5 mm | 0.874 | 0.874 | +0.0001 [-0.0019, +0.0021] | 0.350 |
| White-surface distance after rigid alignment (mm) | 1.468 | 1.467 | -0.0007 [-0.0159, +0.0147] | 6.962 |
| Rigid rotation between acquisitions (°) | 0.613 | 1.099 | +0.4859 [+0.1508, +0.9518] | 3.548 |
| Rigid translation between acquisitions (mm) | 0.441 | 0.808 | +0.3665 [+0.1342, +0.6743] | 3.540 |

Table S3: **Individual specificity of three-hinge gyral configurations relative to cortical folding measures.** Each map was compared between acquisitions as in Table 3, and values are averaged over hemispheres. The gyral skeleton map is a Gaussian function ($\sigma = 2$ mm) of the geodesic distance to the nearest skeleton vertex. The folding-adjusted 3HG map is the residual of a vertexwise linear regression of the 3HG map on the sulcal depth, mean curvature and gyral skeleton maps of the same acquisition. $\Delta S$ is the difference between within-subject and between-subject similarity. $d^*$ is the standardized separation between the within-subject and between-subject similarity distributions. ID acc. is the percentage of participants whose first acquisition was most similar to their own second acquisition, averaged over both directions. For OASIS-1, similarities were averaged over all MR1 $\times$ MR2 acquisition pairs.

| | | Similarity | | | | |
| --- | --- | --- | --- | --- | --- | --- |
| Dataset | Map | Within-subject | Between-subject | $\Delta S$ | $d^*$ | ID acc. (%) |
| HCP-YA Retest | Sulcal depth | 0.974 | 0.628 | 0.346 | 12.7 | 100.0 |
| | Mean curvature | 0.883 | 0.237 | 0.646 | 23.8 | 100.0 |
| | Gyral skeleton | 0.860 | 0.285 | 0.575 | 23.3 | 100.0 |
| | 3HG | 0.711 | 0.124 | 0.587 | 22.4 | 100.0 |
| | 3HG, folding-adjusted | 0.649 | 0.053 | 0.595 | 22.1 | 100.0 |
| Kirby21 | Sulcal depth | 0.984 | 0.715 | 0.269 | 10.7 | 100.0 |
| | Mean curvature | 0.917 | 0.344 | 0.574 | 21.3 | 100.0 |
| | Gyral skeleton | 0.894 | 0.364 | 0.530 | 20.4 | 100.0 |
| | 3HG | 0.756 | 0.162 | 0.594 | 19.5 | 100.0 |
| | 3HG, folding-adjusted | 0.699 | 0.074 | 0.625 | 18.5 | 100.0 |
| OASIS-1 | Sulcal depth | 0.978 | 0.712 | 0.266 | 12.0 | 100.0 |
| | Mean curvature | 0.888 | 0.341 | 0.547 | 20.5 | 100.0 |
| | Gyral skeleton | 0.868 | 0.368 | 0.501 | 24.6 | 100.0 |
| | 3HG | 0.713 | 0.167 | 0.546 | 24.3 | 100.0 |
| | 3HG, folding-adjusted | 0.647 | 0.075 | 0.572 | 23.0 | 100.0 |

Table S4: **Population template reproducibility across repeated acquisitions and independent subject groups.** Template correspondence is compared between repeated acquisitions of the same HCP-YA participants and independent participant groups. Reference values are summarized across 50 random splits; exceedance counts are descriptive rather than permutation-test results.

| | | | Independent groups | | |
|---|---|---|---|---|---|
| Hemi. | Statistic | Repeated | Mean ± SD | Range | Splits |
| LH | Seed matching | 0.739 | 0.610 ± 0.029 | 0.552–0.660 | 0/50 |
| | Displacement (mm) | 1.88 | 2.70 ± 0.17 | 2.19–3.16 | 0/50 |
| | ARI | 0.652 | 0.589 ± 0.017 | 0.551–0.621 | 0/50 |
| RH | Seed matching | 0.695 | 0.598 ± 0.026 | 0.539–0.648 | 0/50 |
| | Displacement (mm) | 1.92 | 2.74 ± 0.23 | 2.17–3.26 | 0/50 |
| | ARI | 0.615 | 0.583 ± 0.012 | 0.558–0.608 | 0/50 |

Table S5: **Sensitivity of delete-d jackknife standard errors to the deletion fraction.** Standard errors of seed matching, displacement, and partition agreement are reported for deletion fractions of 10%, 20%, and 30%. Parenthetical values indicate Monte Carlo uncertainty.

| | | | SE | | |
|---|---|---|---|---|---|
| Dataset | Hemi. | $d$ | Seed matching | Displacement (mm) | ARI |
| HCP-YA Retest | LH | 10% | 0.071 (0.007) | 0.583 (0.055) | 0.051 (0.006) |
| | | 20% | 0.048 (0.005) | 0.376 (0.034) | 0.035 (0.003) |
| | | 30% | 0.042 (0.004) | 0.274 (0.025) | 0.027 (0.003) |
| | RH | 10% | 0.075 (0.007) | 0.508 (0.044) | 0.062 (0.006) |
| | | 20% | 0.053 (0.005) | 0.297 (0.027) | 0.027 (0.002) |
| | | 30% | 0.040 (0.004) | 0.210 (0.020) | 0.027 (0.003) |
| Kirby21 | LH | 10% | 0.067 (0.005) | 0.453 (0.042) | 0.039 (0.004) |
| | | 20% | 0.053 (0.005) | 0.322 (0.028) | 0.035 (0.003) |
| | | 30% | 0.039 (0.004) | 0.216 (0.022) | 0.026 (0.002) |
| | RH | 10% | 0.059 (0.006) | 0.423 (0.071) | 0.046 (0.005) |
| | | 20% | 0.050 (0.004) | 0.283 (0.024) | 0.032 (0.002) |
| | | 30% | 0.035 (0.003) | 0.207 (0.018) | 0.024 (0.002) |
| OASIS-1, within session | LH | 10% | 0.059 (0.006) | 0.299 (0.032) | 0.040 (0.004) |
| | | 20% | 0.042 (0.004) | 0.265 (0.023) | 0.031 (0.003) |
| | | 30% | 0.042 (0.004) | 0.190 (0.019) | 0.025 (0.002) |
| | RH | 10% | 0.087 (0.009) | 0.479 (0.044) | 0.050 (0.004) |
| | | 20% | 0.058 (0.006) | 0.351 (0.033) | 0.034 (0.003) |
| | | 30% | 0.047 (0.004) | 0.223 (0.022) | 0.031 (0.003) |
| OASIS-1, between session | LH | 10% | 0.079 (0.007) | 0.354 (0.041) | 0.051 (0.004) |
| | | 20% | 0.054 (0.005) | 0.241 (0.023) | 0.032 (0.004) |
| | | 30% | 0.038 (0.004) | 0.203 (0.031) | 0.026 (0.003) |
| | RH | 10% | 0.088 (0.007) | 0.262 (0.026) | 0.051 (0.004) |
| | | 20% | 0.051 (0.004) | 0.236 (0.024) | 0.026 (0.003) |
| | | 30% | 0.036 (0.004) | 0.160 (0.017) | 0.024 (0.002) |

Table S6: **Sensitivity of population template reproducibility to subject subsampling.** Full-sample estimates are compared with the median and 2.5th–97.5th percentile range across 50 random subsets retaining 80% of participants. Subsampling ranges are descriptive and do not represent confidence intervals.

| Statistic | Dataset / condition | Hemisphere | Full sample | 80% subsample median | 80% subsample range |
| --- | --- | --- | --- | --- | --- |
| Seed matching | HCP-YA Retest | LH | 0.739 | 0.732 | 0.681–0.772 |
| | HCP-YA Retest | RH | 0.695 | 0.730 | 0.688–0.783 |
| | Kirby21 between-visit | LH | 0.733 | 0.752 | 0.720–0.813 |
| | Kirby21 between-visit | RH | 0.756 | 0.746 | 0.708–0.801 |
| | OASIS within-session | LH | 0.751 | 0.760 | 0.720–0.798 |
| | OASIS within-session | RH | 0.794 | 0.761 | 0.708–0.813 |
| | OASIS between-session | LH | 0.804 | 0.744 | 0.686–0.778 |
| | OASIS between-session | RH | 0.769 | 0.741 | 0.695–0.783 |
| Seed displacement (mm) | HCP-YA Retest | LH | 1.88 | 2.08 | 1.79–2.46 |
| | HCP-YA Retest | RH | 1.92 | 2.02 | 1.72–2.26 |
| | Kirby21 between-visit | LH | 1.75 | 1.78 | 1.53–2.11 |
| | Kirby21 between-visit | RH | 1.60 | 1.75 | 1.58–2.05 |
| | OASIS within-session | LH | 1.59 | 1.87 | 1.62–2.07 |
| | OASIS within-session | RH | 1.68 | 1.92 | 1.58–2.26 |
| | OASIS between-session | LH | 1.80 | 1.83 | 1.59–2.08 |
| | OASIS between-session | RH | 1.82 | 1.81 | 1.62–2.07 |
| Partition ARI | HCP-YA Retest | LH | 0.652 | 0.643 | 0.609–0.671 |
| | HCP-YA Retest | RH | 0.615 | 0.636 | 0.613–0.657 |
| | Kirby21 between-visit | LH | 0.655 | 0.674 | 0.643–0.703 |
| | Kirby21 between-visit | RH | 0.671 | 0.670 | 0.645–0.699 |
| | OASIS within-session | LH | 0.685 | 0.672 | 0.644–0.695 |
| | OASIS within-session | RH | 0.713 | 0.685 | 0.651–0.717 |
| | OASIS between-session | LH | 0.679 | 0.653 | 0.618–0.684 |
| | OASIS between-session | RH | 0.681 | 0.677 | 0.654–0.702 |

Table S7: **Sample-size dependence of population template reproducibility.** For each sample size $n$, two disjoint random groups of $n$ HCP-YA template-training participants were drawn in each of 20 splits, and a template and density map were built from each group and compared. Values are means over splits, and the 2.5th–97.5th percentiles over splits are given below each value. Seeds is the number of seeds in the two templates.

| | | | Template | | | Density |
|---|---|---|---|---|---|---|
| $n$ | Hemi. | Seeds | Matching | Displ. (mm) | ARI | $r$ |
| 20 | LH | 202/201 | 0.547<br>(0.505–0.596) | 2.96<br>(2.59–3.30) | 0.557<br>(0.535–0.576) | 0.740<br>(0.724–0.759) |
| | RH | 204/204 | 0.531<br>(0.481–0.589) | 3.05<br>(2.69–3.55) | 0.548<br>(0.526–0.572) | 0.732<br>(0.711–0.751) |
| 40 | LH | 195/198 | 0.596<br>(0.568–0.644) | 2.74<br>(2.39–3.00) | 0.582<br>(0.556–0.597) | 0.851<br>(0.841–0.860) |
| | RH | 192/198 | 0.599<br>(0.540–0.645) | 2.78<br>(2.54–3.07) | 0.578<br>(0.549–0.610) | 0.847<br>(0.839–0.855) |
| 80 | LH | 186/187 | 0.657<br>(0.617–0.694) | 2.53<br>(2.20–2.82) | 0.611<br>(0.589–0.639) | 0.918<br>(0.913–0.922) |
| | RH | 186/185 | 0.636<br>(0.564–0.703) | 2.44<br>(2.14–2.74) | 0.608<br>(0.583–0.633) | 0.918<br>(0.912–0.925) |
| 160 | LH | 171/172 | 0.698<br>(0.646–0.734) | 2.21<br>(1.83–2.63) | 0.653<br>(0.625–0.674) | 0.958<br>(0.955–0.961) |
| | RH | 172/172 | 0.688<br>(0.637–0.738) | 2.17<br>(1.93–2.41) | 0.648<br>(0.619–0.676) | 0.957<br>(0.954–0.959) |
| 320 | LH | 158/158 | 0.744<br>(0.688–0.796) | 1.84<br>(1.56–2.11) | 0.693<br>(0.666–0.732) | 0.979<br>(0.978–0.980) |
| | RH | 158/158 | 0.728<br>(0.696–0.799) | 1.79<br>(1.52–2.19) | 0.689<br>(0.658–0.721) | 0.978<br>(0.976–0.979) |
| 500 | LH | 149/151 | 0.769<br>(0.726–0.825) | 1.56<br>(1.34–1.90) | 0.718<br>(0.680–0.750) | 0.986<br>(0.985–0.987) |
| | RH | 150/152 | 0.755<br>(0.701–0.804) | 1.68<br>(1.40–2.05) | 0.699<br>(0.661–0.742) | 0.986<br>(0.985–0.987) |

Table S8: **Sensitivity of 3HG analyses to family structure in HCP-YA.** Participant-level and family-level analyses are compared for the confidence intervals of individual specificity, the jackknife intervals of population density agreement, the subsampling sensitivity of repeated-acquisition templates, and the sample-size analyses. The family-level bootstrap resampled the 25 families with replacement, and the family-level jackknife omitted one family at a time. For template sensitivity, each of 50 subsets retained 20 of the 25 families. In the family-disjoint sample-size analysis, no family contributed to both groups of a split, although relatives could appear within the same group. The two sampling schemes had similar age and sex distributions but differed in the proportion of related participants within each group. Intervals are 95% confidence intervals for individual specificity and population density, ranges over subsets for template subsampling, and 2.5th–97.5th percentiles over splits for sample size. Sample-size values are averaged over hemispheres.

| Analysis | Hemisphere | Statistic | Estimate | Subject-level | Family-level |
| --- | --- | --- | --- | --- | --- |
| Individual specificity (Table 2) | LH | $\Delta S$ | 0.584 | [0.574, 0.595] | [0.574, 0.592] |
| Individual specificity (Table 2) | RH | $\Delta S$ | 0.590 | [0.578, 0.602] | [0.577, 0.601] |
| Population density (Table 3) | LH | Density $r$ | 0.954 | (0.949–0.958) | (0.947–0.960) |
| Population density (Table 3) | RH | Density $r$ | 0.954 | (0.949–0.958) | (0.950–0.957) |
| Template, 80% subsampling (Table S6) | LH | Seed matching | 0.739 | 0.732 [0.681–0.772] | 0.739 [0.689–0.786] |
| Template, 80% subsampling (Table S6) | LH | Partition ARI | 0.652 | 0.643 [0.609–0.671] | 0.643 [0.612–0.683] |
| Template, 80% subsampling (Table S6) | RH | Seed matching | 0.695 | 0.730 [0.688–0.783] | 0.745 [0.663–0.781] |
| Template, 80% subsampling (Table S6) | RH | Partition ARI | 0.615 | 0.636 [0.613–0.657] | 0.646 [0.603–0.672] |
| Sample size, n = 20 (Table S7) | mean | Seed matching | — | 0.539 [0.506–0.589] | 0.541 [0.499–0.575] |
| Sample size, n = 20 (Table S7) | mean | Partition ARI | — | 0.553 [0.533–0.570] | 0.551 [0.538–0.572] |
| Sample size, n = 80 (Table S7) | mean | Seed matching | — | 0.647 [0.609–0.685] | 0.647 [0.615–0.679] |
| Sample size, n = 80 (Table S7) | mean | Partition ARI | — | 0.609 [0.587–0.620] | 0.613 [0.597–0.632] |
| Sample size, n = 320 (Table S7) | mean | Seed matching | — | 0.736 [0.704–0.771] | 0.744 [0.706–0.779] |
| Sample size, n = 320 (Table S7) | mean | Partition ARI | — | 0.691 [0.670–0.711] | 0.689 [0.671–0.709] |
| Sample size, n = 500 (Table S7) | mean | Seed matching | — | 0.762 [0.724–0.792] | 0.764 [0.722–0.811] |
| Sample size, n = 500 (Table S7) | mean | Partition ARI | — | 0.708 [0.686–0.740] | 0.714 [0.689–0.739] |

Table S9: **Regional reliability of three-hinge gyral landmarks across datasets.** Regional matching rates were calculated using the Desikan–Killiany parcellation for HCP-YA Retest, Kirby21, and OASIS-1 (within- and between-session comparisons). For each region, the table reports the number of detected and matched landmarks, the raw matching proportion, and the empirical-Bayes estimate with its 95% posterior credible interval. Empirical-Bayes estimates were obtained from a beta-binomial model fitted separately for each acquisition condition, with regions containing fewer landmarks receiving greater shrinkage towards the condition-specific mean. Regions without detected landmarks were not assigned an estimate.

| Region | Hem. | HCP-YA | | Kirby21 | | OASIS within | | OASIS between | |
| --- | --- | --- | --- | --- | --- | --- | --- | --- | --- |
| | | **Raw (n)** | **EB [95% CrI]** | **Raw (n)** | **EB [95% CrI]** | **Raw (n)** | **EB [95% CrI]** | **Raw (n)** | **EB [95% CrI]** |
| Banks of STS | LH | 0.91 (57) | 0.89 [0.79–0.96] | 0.88 (32) | 0.89 [0.82–0.95] | 0.85 (28) | 0.86 [0.79–0.92] | 0.81 (28) | 0.86 [0.78–0.92] |
| Caudal anterior cingulate | LH | 0.46 (24) | 0.71 [0.55–0.85] | 0.90 (21) | 0.90 [0.82–0.96] | 0.86 (10) | 0.86 [0.79–0.92] | 0.86 (10) | 0.86 [0.79–0.93] |
| Caudal middle frontal | LH | 0.90 (262) | 0.89 [0.84–0.94] | 0.91 (129) | 0.91 [0.85–0.95] | 0.90 (99) | 0.88 [0.82–0.92] | 0.88 (99) | 0.87 [0.81–0.92] |
| Cuneus | LH | 0.88 (325) | 0.87 [0.82–0.92] | 0.89 (133) | 0.90 [0.84–0.94] | 0.84 (116) | 0.86 [0.80–0.91] | 0.85 (116) | 0.86 [0.80–0.91] |
| Entorhinal | LH | 0.65 (75) | 0.73 [0.61–0.83] | 0.79 (43) | 0.87 [0.80–0.93] | 0.71 (41) | 0.84 [0.77–0.90] | 0.71 (41) | 0.84 [0.76–0.90] |
| Fusiform | LH | 0.82 (465) | 0.82 [0.77–0.87] | 0.86 (231) | 0.88 [0.82–0.92] | 0.85 (206) | 0.85 [0.80–0.90] | 0.85 (206) | 0.86 [0.80–0.90] |
| Inferior parietal | LH | 0.92 (678) | 0.92 [0.88–0.94] | 0.94 (321) | 0.93 [0.89–0.96] | 0.90 (268) | 0.89 [0.84–0.93] | 0.90 (268) | 0.89 [0.84–0.92] |
| Inferior temporal | LH | 0.89 (472) | 0.89 [0.85–0.92] | 0.92 (224) | 0.91 [0.86–0.95] | 0.90 (208) | 0.88 [0.83–0.92] | 0.90 (208) | 0.89 [0.84–0.93] |
| Isthmus cingulate | LH | 0.77 (132) | 0.79 [0.70–0.87] | 0.82 (76) | 0.87 [0.80–0.93] | 0.87 (85) | 0.87 [0.81–0.92] | 0.87 (85) | 0.86 [0.80–0.92] |
| Lateral occipital | LH | 0.92 (1035) | 0.92 [0.89–0.94] | 0.91 (491) | 0.91 [0.87–0.94] | 0.85 (436) | 0.86 [0.82–0.89] | 0.86 (436) | 0.86 [0.82–0.90] |
| Lateral orbitofrontal | LH | 0.71 (333) | 0.73 [0.67–0.79] | 0.79 (186) | 0.84 [0.77–0.89] | 0.76 (172) | 0.81 [0.75–0.87] | 0.76 (172) | 0.81 [0.75–0.87] |
| Lingual | LH | 0.88 (412) | 0.88 [0.83–0.92] | 0.91 (183) | 0.91 [0.86–0.95] | 0.79 (160) | 0.83 [0.77–0.88] | 0.78 (160) | 0.82 [0.76–0.88] |
| Medial orbitofrontal | LH | 0.80 (285) | 0.80 [0.74–0.86] | 0.79 (150) | 0.84 [0.78–0.90] | 0.78 (152) | 0.83 [0.77–0.88] | 0.78 (152) | 0.83 [0.77–0.88] |
| Middle temporal | LH | 0.92 (435) | 0.92 [0.88–0.95] | 0.95 (241) | 0.93 [0.89–0.96] | 0.92 (241) | 0.89 [0.85–0.93] | 0.91 (241) | 0.89 [0.84–0.93] |
| Parahippocampal | LH | 0.84 (157) | 0.84 [0.77–0.91] | 0.77 (87) | 0.85 [0.78–0.91] | 0.81 (73) | 0.85 [0.79–0.91] | 0.81 (73) | 0.85 [0.78–0.91] |
| Paracentral | LH | 0.91 (224) | 0.90 [0.84–0.94] | 0.97 (120) | 0.94 [0.89–0.97] | 0.89 (104) | 0.87 [0.81–0.92] | 0.90 (104) | 0.88 [0.82–0.93] |
| Pars opercularis | LH | 0.93 (167) | 0.92 [0.86–0.96] | 0.93 (108) | 0.91 [0.85–0.96] | 0.93 (87) | 0.88 [0.83–0.93] | 0.92 (87) | 0.88 [0.82–0.93] |
| Pars orbitalis | LH | 0.92 (177) | 0.90 [0.84–0.95] | 0.97 (98) | 0.93 [0.88–0.97] | 0.91 (80) | 0.88 [0.82–0.93] | 0.90 (80) | 0.88 [0.81–0.93] |
| Pars triangularis | LH | 0.96 (176) | 0.94 [0.89–0.98] | 0.93 (89) | 0.91 [0.85–0.96] | 0.89 (84) | 0.87 [0.81–0.92] | 0.90 (84) | 0.87 [0.81–0.93] |
| Pericalcarine | LH | 0.89 (54) | 0.87 [0.77–0.95] | 0.88 (24) | 0.90 [0.82–0.95] | 0.74 (23) | 0.85 [0.78–0.91] | 0.77 (23) | 0.85 [0.78–0.91] |
| Postcentral | LH | 0.92 (486) | 0.91 [0.88–0.95] | 0.91 (216) | 0.90 [0.86–0.94] | 0.84 (228) | 0.85 [0.80–0.90] | 0.85 (228) | 0.85 [0.80–0.90] |
| Posterior cingulate | LH | 0.76 (172) | 0.78 [0.70–0.85] | 0.86 (116) | 0.88 [0.82–0.93] | 0.80 (95) | 0.84 [0.78–0.90] | 0.76 (95) | 0.83 [0.76–0.89] |
| Precentral | LH | 0.94 (527) | 0.93 [0.90–0.96] | 0.95 (237) | 0.93 [0.89–0.96] | 0.90 (235) | 0.89 [0.84–0.92] | 0.91 (235) | 0.89 [0.84–0.93] |
| Precuneus | LH | 0.88 (504) | 0.88 [0.84–0.92] | 0.94 (232) | 0.92 [0.88–0.96] | 0.90 (215) | 0.88 [0.84–0.92] | 0.91 (215) | 0.89 [0.84–0.93] |
| Rostral anterior cingulate | LH | 0.59 (29) | 0.75 [0.59–0.87] | 0.79 (14) | 0.89 [0.81–0.95] | 0.70 (18) | 0.85 [0.78–0.91] | 0.70 (18) | 0.85 [0.77–0.91] |
| Rostral middle frontal | LH | 0.91 (907) | 0.91 [0.88–0.94] | 0.94 (432) | 0.93 [0.90–0.96] | 0.90 (406) | 0.89 [0.85–0.92] | 0.90 (406) | 0.89 [0.85–0.92] |
| Superior frontal | LH | 0.92 (1611) | 0.92 [0.90–0.93] | 0.93 (735) | 0.92 [0.90–0.95] | 0.91 (770) | 0.90 [0.87–0.93] | 0.91 (770) | 0.90 [0.87–0.93] |
| Superior parietal | LH | 0.93 (656) | 0.92 [0.89–0.95] | 0.94 (352) | 0.93 [0.90–0.96] | 0.89 (312) | 0.88 [0.84–0.92] | 0.89 (312) | 0.88 [0.84–0.92] |
| Superior temporal | LH | 0.83 (323) | 0.83 [0.77–0.88] | 0.89 (157) | 0.90 [0.84–0.94] | 0.89 (163) | 0.88 [0.83–0.92] | 0.88 (163) | 0.87 [0.82–0.92] |
| Supramarginal | LH | 0.91 (381) | 0.91 [0.86–0.94] | 0.93 (207) | 0.92 [0.87–0.95] | 0.89 (220) | 0.88 [0.83–0.92] | 0.89 (220) | 0.88 [0.83–0.92] |
| Frontal pole | LH | 0.92 (175) | 0.91 [0.85–0.95] | 0.88 (86) | 0.89 [0.83–0.94] | 0.87 (82) | 0.87 [0.80–0.92] | 0.88 (82) | 0.87 [0.80–0.92] |
| Temporal pole | LH | 0.74 (172) | 0.76 [0.68–0.84] | 0.94 (88) | 0.92 [0.86–0.96] | 0.86 (76) | 0.86 [0.80–0.91] | 0.87 (76) | 0.87 [0.80–0.92] |
| Transverse temporal | LH | 0.75 (12) | 0.83 [0.67–0.94] | 0.83 (6) | 0.90 [0.82–0.96] | 0.85 (3) | 0.86 [0.79–0.92] | 0.87 (3) | 0.86 [0.79–0.93] |

*Continued on next page*

*Table S9 (continued)*

| Region | Hem. | HCP-YA | | Kirby21 | | OASIS within | | OASIS between | |
|---|---|---|---|---|---|---|---|---|---|
| | | **Raw (n)** | **EB [95% CrI]** | **Raw (n)** | **EB [95% CrI]** | **Raw (n)** | **EB [95% CrI]** | **Raw (n)** | **EB [95% CrI]** |
| Insula | LH | 0.23 (35) | 0.57 [0.42–0.72] | 0.54 (26) | 0.84 [0.75–0.91] | 0.32 (12) | 0.83 [0.76–0.90] | 0.20 (12) | 0.82 [0.74–0.89] |
| Banks of STS | RH | 0.82 (73) | 0.83 [0.73–0.92] | 0.86 (14) | 0.90 [0.82–0.95] | 0.84 (16) | 0.86 [0.79–0.92] | 0.86 (16) | 0.86 [0.79–0.92] |
| Caudal anterior cingulate | RH | 0.74 (34) | 0.80 [0.66–0.91] | 0.77 (31) | 0.88 [0.80–0.94] | 0.78 (36) | 0.85 [0.78–0.91] | 0.80 (36) | 0.85 [0.78–0.91] |
| Caudal middle frontal | RH | 0.90 (206) | 0.89 [0.84–0.94] | 0.92 (98) | 0.91 [0.85–0.95] | 0.92 (90) | 0.88 [0.82–0.93] | 0.91 (90) | 0.88 [0.82–0.93] |
| Cuneus | RH | 0.90 (365) | 0.89 [0.85–0.93] | 0.92 (185) | 0.91 [0.87–0.95] | 0.87 (158) | 0.87 [0.81–0.91] | 0.87 (158) | 0.87 [0.81–0.91] |
| Entorhinal | RH | 0.86 (121) | 0.86 [0.78–0.92] | 0.76 (55) | 0.86 [0.78–0.92] | 0.75 (54) | 0.84 [0.77–0.90] | 0.76 (54) | 0.84 [0.77–0.90] |
| Fusiform | RH | 0.84 (416) | 0.84 [0.79–0.89] | 0.93 (245) | 0.92 [0.87–0.95] | 0.85 (210) | 0.86 [0.81–0.90] | 0.84 (210) | 0.85 [0.80–0.90] |
| Inferior parietal | RH | 0.94 (682) | 0.94 [0.91–0.96] | 0.95 (319) | 0.93 [0.90–0.96] | 0.91 (300) | 0.89 [0.85–0.93] | 0.91 (300) | 0.89 [0.85–0.93] |
| Inferior temporal | RH | 0.83 (422) | 0.84 [0.79–0.88] | 0.89 (215) | 0.90 [0.85–0.94] | 0.83 (206) | 0.84 [0.79–0.89] | 0.83 (206) | 0.84 [0.79–0.89] |
| Isthmus cingulate | RH | 0.85 (118) | 0.85 [0.76–0.92] | 0.94 (88) | 0.92 [0.86–0.96] | 0.87 (68) | 0.87 [0.80–0.92] | 0.88 (68) | 0.87 [0.80–0.92] |
| Lateral occipital | RH | 0.90 (1009) | 0.90 [0.87–0.93] | 0.93 (518) | 0.92 [0.89–0.95] | 0.86 (447) | 0.86 [0.82–0.90] | 0.86 (447) | 0.86 [0.82–0.90] |
| Lateral orbitofrontal | RH | 0.75 (363) | 0.76 [0.70–0.82] | 0.80 (178) | 0.84 [0.78–0.90] | 0.81 (171) | 0.84 [0.78–0.89] | 0.80 (171) | 0.83 [0.77–0.88] |
| Lingual | RH | 0.82 (452) | 0.82 [0.77–0.87] | 0.93 (213) | 0.92 [0.87–0.95] | 0.83 (197) | 0.85 [0.80–0.90] | 0.84 (197) | 0.85 [0.80–0.90] |
| Medial orbitofrontal | RH | 0.74 (318) | 0.75 [0.68–0.81] | 0.86 (112) | 0.88 [0.82–0.93] | 0.77 (134) | 0.83 [0.77–0.88] | 0.77 (134) | 0.82 [0.76–0.88] |
| Middle temporal | RH | 0.91 (468) | 0.90 [0.86–0.94] | 0.90 (217) | 0.90 [0.85–0.94] | 0.90 (228) | 0.88 [0.84–0.92] | 0.91 (228) | 0.89 [0.84–0.93] |
| Parahippocampal | RH | 0.82 (162) | 0.83 [0.75–0.89] | 0.85 (81) | 0.88 [0.81–0.94] | 0.83 (60) | 0.86 [0.79–0.91] | 0.83 (60) | 0.86 [0.79–0.91] |
| Paracentral | RH | 0.91 (235) | 0.90 [0.85–0.95] | 0.90 (110) | 0.90 [0.84–0.95] | 0.87 (101) | 0.87 [0.81–0.92] | 0.87 (101) | 0.87 [0.81–0.92] |
| Pars opercularis | RH | 0.95 (87) | 0.92 [0.85–0.97] | 0.83 (48) | 0.88 [0.81–0.94] | 0.95 (43) | 0.88 [0.82–0.93] | 0.96 (43) | 0.88 [0.82–0.94] |
| Pars orbitalis | RH | 0.91 (240) | 0.90 [0.85–0.94] | 0.97 (135) | 0.94 [0.89–0.97] | 0.92 (108) | 0.89 [0.83–0.93] | 0.91 (108) | 0.88 [0.82–0.93] |
| Pars triangularis | RH | 0.93 (206) | 0.92 [0.87–0.96] | 0.91 (104) | 0.91 [0.85–0.95] | 0.96 (111) | 0.90 [0.85–0.94] | 0.96 (111) | 0.90 [0.85–0.94] |
| Pericalcarine | RH | 0.81 (53) | 0.83 [0.71–0.92] | 0.83 (18) | 0.89 [0.81–0.95] | 0.60 (15) | 0.85 [0.77–0.91] | 0.64 (15) | 0.85 [0.77–0.91] |
| Postcentral | RH | 0.91 (451) | 0.90 [0.86–0.94] | 0.90 (194) | 0.90 [0.85–0.94] | 0.90 (221) | 0.89 [0.84–0.93] | 0.90 (221) | 0.89 [0.84–0.93] |
| Posterior cingulate | RH | 0.80 (166) | 0.81 [0.73–0.88] | 0.96 (134) | 0.93 [0.88–0.97] | 0.82 (122) | 0.85 [0.79–0.90] | 0.83 (122) | 0.85 [0.79–0.90] |
| Precentral | RH | 0.95 (509) | 0.94 [0.91–0.97] | 0.95 (278) | 0.93 [0.89–0.96] | 0.93 (252) | 0.90 [0.86–0.94] | 0.93 (252) | 0.90 [0.86–0.94] |
| Precuneus | RH | 0.92 (465) | 0.91 [0.88–0.94] | 0.96 (201) | 0.94 [0.89–0.97] | 0.89 (198) | 0.88 [0.83–0.92] | 0.89 (198) | 0.88 [0.83–0.92] |
| Rostral anterior cingulate | RH | 0.70 (20) | 0.81 [0.65–0.92] | 0.62 (16) | 0.87 [0.79–0.94] | 0.72 (10) | 0.86 [0.78–0.92] | 0.65 (10) | 0.85 [0.77–0.92] |
| Rostral middle frontal | RH | 0.91 (978) | 0.91 [0.88–0.93] | 0.93 (436) | 0.92 [0.89–0.95] | 0.91 (438) | 0.89 [0.86–0.93] | 0.91 (438) | 0.90 [0.86–0.93] |
| Superior frontal | RH | 0.92 (1580) | 0.91 [0.89–0.93] | 0.90 (704) | 0.90 [0.87–0.93] | 0.92 (775) | 0.91 [0.88–0.93] | 0.92 (775) | 0.91 [0.88–0.93] |
| Superior parietal | RH | 0.93 (682) | 0.93 [0.90–0.95] | 0.92 (369) | 0.91 [0.88–0.95] | 0.90 (357) | 0.89 [0.85–0.92] | 0.89 (357) | 0.88 [0.84–0.92] |
| Superior temporal | RH | 0.87 (372) | 0.87 [0.82–0.91] | 0.79 (185) | 0.84 [0.77–0.89] | 0.82 (190) | 0.84 [0.79–0.89] | 0.82 (190) | 0.84 [0.78–0.89] |
| Supramarginal | RH | 0.94 (389) | 0.93 [0.90–0.96] | 0.94 (188) | 0.92 [0.87–0.96] | 0.91 (190) | 0.89 [0.84–0.93] | 0.91 (190) | 0.89 [0.84–0.93] |
| Frontal pole | RH | 0.90 (168) | 0.89 [0.82–0.94] | 0.93 (73) | 0.91 [0.85–0.96] | 0.90 (73) | 0.87 [0.81–0.92] | 0.90 (73) | 0.87 [0.81–0.93] |
| Temporal pole | RH | 0.86 (167) | 0.86 [0.79–0.92] | 0.84 (88) | 0.88 [0.81–0.93] | 0.75 (94) | 0.83 [0.76–0.88] | 0.76 (94) | 0.83 [0.76–0.89] |
| Transverse temporal | RH | 0.00 (1) | 0.84 [0.66–0.96] | – (0) | – | – (0) | – | – (0) | – |

| | | | | | | | | | |
|---|---|---|---|---|---|---|---|---|---|
| Insula | RH | 0.39 (44) | 0.62 [0.47–0.75] | 0.74 (31) | 0.87 [0.79–0.93] | 0.45 (29) | 0.81 [0.73–0.88] | 0.41 (29) | 0.80 [0.72–0.87] |

Raw: pooled ratio of matched to all landmarks in the region (counts summed over subjects and both acquisitions; OASIS-1 counts averaged over each subject’s run pairs, hence non-integer n, shown rounded); n: number of landmarks. EB: posterior mean and 95% equal-tailed credible interval under a beta-binomial model fitted by maximum likelihood to all regions of the condition (both hemispheres; counts halved because each matched pair contributes one matched landmark in each acquisition); prior mean (mean regional rate) HCP-YA 0.856, Kirby21 0.900, OASIS within 0.865, OASIS between 0.864; prior strength (a + b) HCP-YA 21, Kirby21 66, OASIS within 97, OASIS between 88. Fig. 2c shows the EB estimate relative to the prior mean. HCP-YA Retest n = 44, Kirby21 n = 21, OASIS-1 n = 20 subjects.

Table S10: **Test–retest reliability and cross-pipeline agreement of three-hinge gyri.** Hemisphere-specific 3HG counts, matching rates, localization displacement, and spatial similarity obtained using FreeSurfer, CIVET, and BrainSuite in HCP-YA Retest. Within-pipeline comparisons were performed between repeated MRI acquisitions, whereas cross-pipeline comparisons used the same acquisition reconstructed by different pipelines. Matching rates were calculated at a 5-mm geodesic distance threshold. Individual specificity ($\Delta S$) was defined as the difference between within-subject and mean between-subject spatial similarity. Values are reported separately for the left (LH) and right (RH) hemispheres. Intervals in parentheses indicate 95% confidence intervals.

| | | | | | Similarity | | |
|---|---|---|---|---|---|---|---|
| Pipeline | Hemi. | 3HGs | Matching | Displ. (mm) | Within | Between | $\Delta S$ |
| *Test–retest, same pipeline* | | | | | | | |
| FreeSurfer 7.4.1 | LH | 145.9 ± 15.3 | 0.885<br>(0.861–0.902) | 1.56<br>(1.42–1.74) | 0.737 | 0.170 | 0.567<br>(0.538–0.590) |
| | RH | 146.6 ± 17.3 | 0.884<br>(0.863–0.902) | 1.61<br>(1.47–1.79) | 0.730 | 0.166 | 0.564<br>(0.537–0.586) |
| CIVET 2.1.1 | LH | 143.7 ± 13.9 | 0.881<br>(0.868–0.894) | 1.68<br>(1.59–1.79) | 0.710 | 0.149 | 0.561<br>(0.542–0.578) |
| | RH | 144.3 ± 15.8 | 0.874<br>(0.853–0.892) | 1.72<br>(1.60–1.87) | 0.704 | 0.149 | 0.556<br>(0.530–0.577) |
| BrainSuite 23a | LH | 133.1 ± 14.2 | 0.879<br>(0.866–0.891) | 1.61<br>(1.50–1.74) | 0.720 | 0.159 | 0.561<br>(0.541–0.579) |
| | RH | 134.5 ± 15.0 | 0.882<br>(0.869–0.894) | 1.58<br>(1.51–1.65) | 0.721 | 0.160 | 0.560<br>(0.543–0.575) |
| *Same acquisition, two pipelines* | | | | | | | |
| FreeSurfer vs. CIVET | LH | — | 0.728<br>(0.703–0.750) | 3.04<br>(2.87–3.26) | 0.494 | 0.145 | 0.349<br>(0.325–0.368) |
| | RH | — | 0.745<br>(0.724–0.765) | 2.88<br>(2.72–3.07) | 0.515 | 0.144 | 0.371<br>(0.353–0.385) |
| FreeSurfer vs. BrainSuite | LH | — | 0.812<br>(0.779–0.836) | 2.15<br>(1.96–2.40) | 0.614 | 0.162 | 0.452<br>(0.416–0.478) |
| | RH | — | 0.821<br>(0.806–0.835) | 2.10<br>(2.01–2.22) | 0.623 | 0.160 | 0.463<br>(0.445–0.478) |
| CIVET vs. BrainSuite | LH | — | 0.681<br>(0.668–0.696) | 3.28<br>(3.16–3.39) | 0.452 | 0.141 | 0.311<br>(0.297–0.323) |
| | RH | — | 0.687<br>(0.671–0.703) | 3.20<br>(3.09–3.32) | 0.461 | 0.141 | 0.320<br>(0.305–0.332) |

Table S11: **Sensitivity of three-hinge gyral extraction to GyralNet parameters.** Each parameter was perturbed in both directions with all others held at their defaults, using both acquisitions of the 44 HCP-YA Retest participants. $\Delta$Count is the change in mean 3HG number per hemisphere (default: 135.6 LH, 136.6 RH). Agreement is the 5-mm one-to-one matching rate between landmarks extracted from the same acquisition with modified versus default parameters. $\Delta R_5$ and $\Delta(\Delta S)$ are changes in the 5-mm test–retest matching rate (default: 0.886 LH, 0.888 RH) and in individual specificity (default: 0.584 LH, 0.590 RH). Bracketed values indicate 95% confidence intervals obtained from family-level bootstrap resampling. Top-1 identification accuracy was 100% for all settings.

| | | Extraction vs. default | | Test–retest change | |
|---|---|---|---|---|---|
| Setting | Hemi. | $\Delta$Count | Agree. (%) | $\Delta R_5\,(\times 10^{-3})$ | $\Delta(\Delta S)\,(\times 10^{-3})$ |
| *Gyral–sulcal refinement* | | | | | |
| $\kappa < -0.024$ | LH | +1.5 [+1.1, +2.0] | 99.2 | +1 [−2, +3] | +1 [−2, +5] |
| | RH | +1.7 [+1.3, +2.0] | 99.3 | −1 [−4, +3] | −1 [−4, +1] |
| $\kappa < -0.036$ | LH | −1.5 [−1.9, −1.2] | 99.2 | +2 [0, +4] | +2 [0, +4] |
| | RH | −1.4 [−1.8, −1.0] | 99.3 | +2 [0, +4] | +2 [+1, +5] |
| *Inner-sulcus detection* | | | | | |
| $\kappa > 0.048$ | LH | +1.6 [+1.1, +2.2] | 98.9 | +1 [−3, +5] | 0 [−6, +5] |
| | RH | +1.4 [+1.0, +1.8] | 99.2 | 0 [−3, +3] | 0 [−3, +4] |
| $\kappa > 0.072$ | LH | −1.7 [−2.2, −1.3] | 99.0 | +2 [−2, +5] | +2 [0, +5] |
| | RH | −1.5 [−2.0, −1.1] | 99.0 | −3 [−7, 0] | −2 [−6, +2] |
| *Missing-branch recovery* | | | | | |
| 4 edges | LH | +7.2 [+6.5, +7.9] | 97.4 | −7 [−9, −4] | −11 [−14, −8] |
| | RH | +7.6 [+6.6, +8.7] | 97.3 | −9 [−12, −7] | −11 [−14, −8] |
| 8 edges | LH | −3.8 [−4.3, −3.2] | 98.5 | +4 [+2, +6] | +7 [+4, +10] |
| | RH | −3.6 [−4.1, −3.1] | 98.7 | +4 [+2, +6] | +5 [+2, +8] |
| *Isolated gyral regions* | | | | | |
| 15 or 25 rings | both | *identical to default output* | | | |
| *Flatness criterion* | | | | | |
| 3 of 6 | LH | −0.1 [−0.2, 0.0] | 100.0 | 0 [0, +1] | 0 [0, +1] |
| | RH | −0.1 [−0.1, 0.0] | 100.0 | 0 [0, +1] | 0 [0, +1] |
| 5 of 6 | LH | +0.2 [+0.1, +0.3] | 99.9 | 0 [−1, 0] | 0 [−1, 0] |
| | RH | +0.1 [0.0, +0.2] | 100.0 | 0 [−1, 0] | 0 [−1, 0] |
| *Junction merging* | | | | | |
| 3 edges | LH | +1.5 [+1.2, +1.8] | 99.3 | +2 [0, +4] | +3 [0, +7] |
| | RH | +1.3 [+1.0, +1.6] | 99.4 | +2 [0, +5] | +2 [0, +4] |
| 5 edges | LH | −2.0 [−2.4, −1.6] | 99.1 | −1 [−3, 0] | −5 [−8, −1] |
| | RH | −1.6 [−2.0, −1.2] | 98.9 | −7 [−10, −4] | −13 [−21, −7] |

### S2 Supplementary Figure

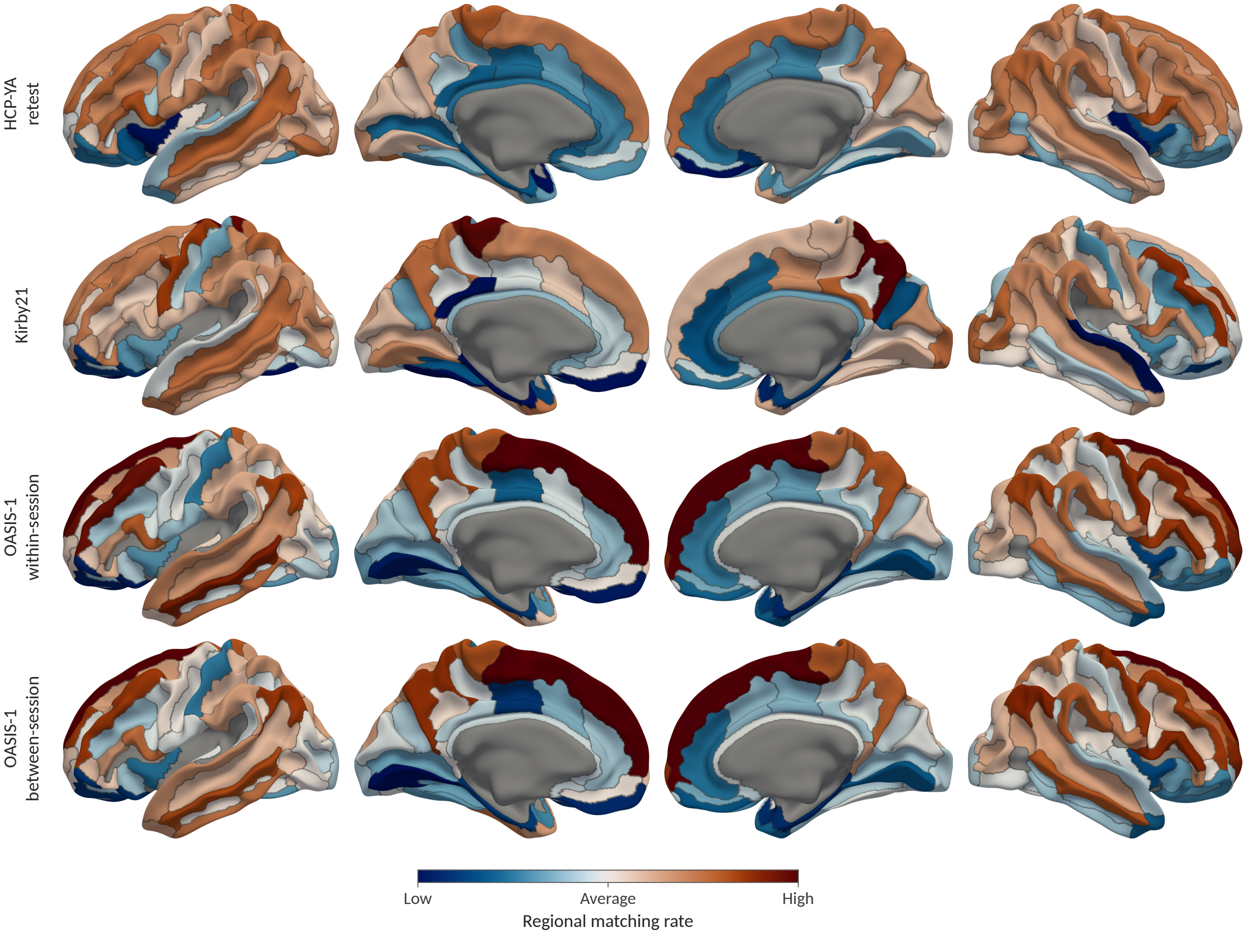


Figure S1: **Regional reliability of three-hinge gyral landmarks using the Destrieux parcellation.** Regional 3HG matching reliability at a 5-mm geodesic distance threshold in HCP-YA Retest, Kirby21, and OASIS-1 (within- and between-session comparisons). Regional matching rates were estimated using a beta-binomial empirical-Bayes model fitted separately for each acquisition condition. Estimates were centered on the condition-specific mean and standardized by the between-region standard deviation, with a common color scale across datasets. Regions with higher or lower reliability relative to the condition-specific mean are shown in contrasting colors. Regions without detected landmarks and the medial wall are shown in dark gray.

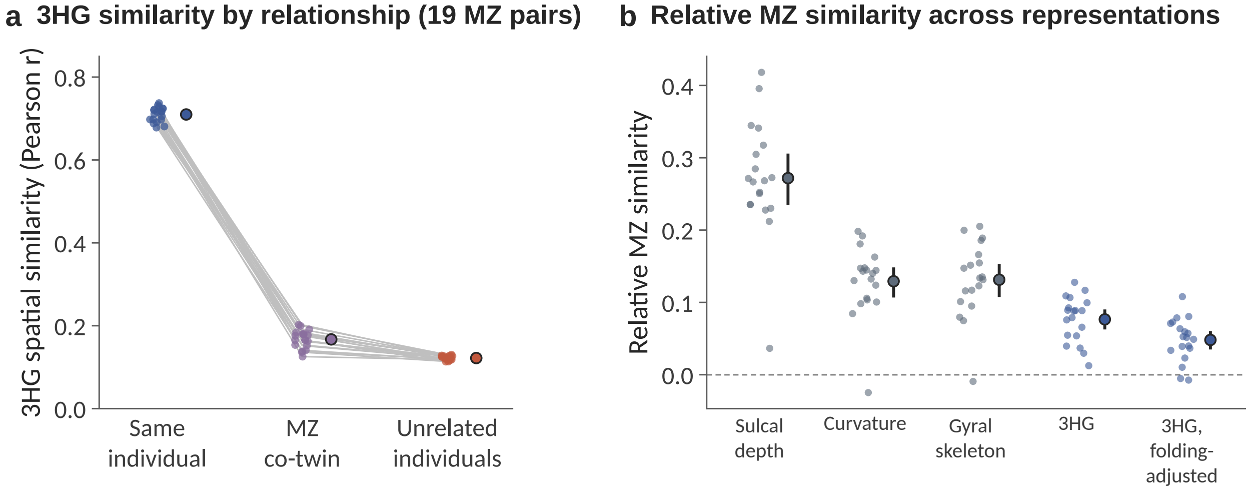


Figure S2: **Spatial similarity of 3HG configurations in monozygotic twins.** (a) Spatial similarity of 3HG maps between repeated acquisitions of the same participant, between monozygotic co-twins, and between members of unrelated families, measured in 19 complete twin pairs from HCP-YA Retest. Grey lines connect the three measurements for each twin pair; large points and error bars indicate group means and twin-pair bootstrap 95% confidence intervals. (b) Relative co-twin similarity for sulcal depth, mean curvature, gyral skeleton, 3HG, and folding-adjusted 3HG maps. For each twin pair this measure was defined as $(S_{\mathrm{MZ}} - S_{\mathrm{unrelated}})/(S_{\mathrm{self}} - S_{\mathrm{unrelated}})$; small points show individual twin pairs and larger points with error bars show means and pair-level bootstrap 95% confidence intervals. Relative co-twin similarity is a descriptive normalization, not a heritability estimate. Among the 44 HCP-YA Retest participants, monozygosity was genotype-confirmed for 36 and self-reported for eight.

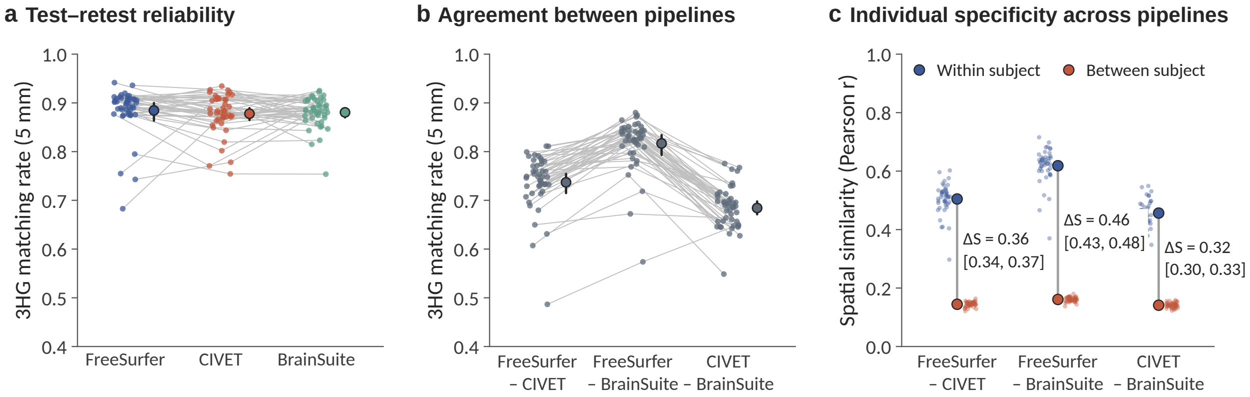


Figure S3: **Sensitivity of three-hinge gyral reliability and individual specificity to cortical surface reconstruction pipelines.** Comparison of FreeSurfer, CIVET, and BrainSuite using repeated structural MRI acquisitions from HCP-YA Retest. (a) Within-pipeline test–retest 3HG matching rates at a 5-mm geodesic distance threshold. (b) Cross-pipeline matching rates obtained from the same MRI acquisitions. In (a) and (b), small markers represent individual participants, connecting lines indicate paired comparisons, and larger markers with vertical intervals show group estimates and their 95% confidence intervals. (c) Individual specificity across reconstruction pipelines. Spatial correlations were calculated between continuous 3HG maps obtained from different pipelines and independent MRI acquisitions, averaging the test-to-retest and retest-to-test comparisons for each pipeline pair. Blue markers indicate within-subject correlations, whereas orange markers indicate each participant's mean correlation with the other 43 participants. Individual specificity ($\Delta S$) was defined as the difference between these two measures. Annotated values show the mean $\Delta S$ and its 95% confidence interval.

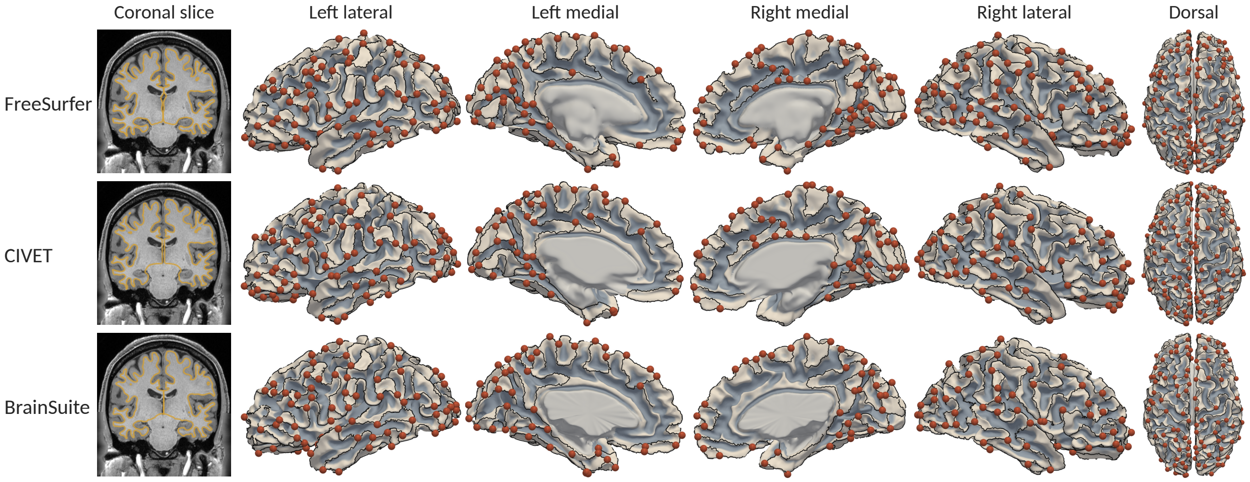


Figure S4: **Cortical surface reconstructions and three-hinge gyral locations across processing pipelines.** Representative example of white matter surfaces reconstructed from the same structural MRI data using FreeSurfer, CIVET, and BrainSuite. Rows correspond to reconstruction pipelines, and columns show a coronal MRI slice with the reconstructed surface boundary, followed by lateral and medial views of both hemispheres and a dorsal view. Detected 3HG locations are indicated by red markers on the reconstructed cortical surfaces.

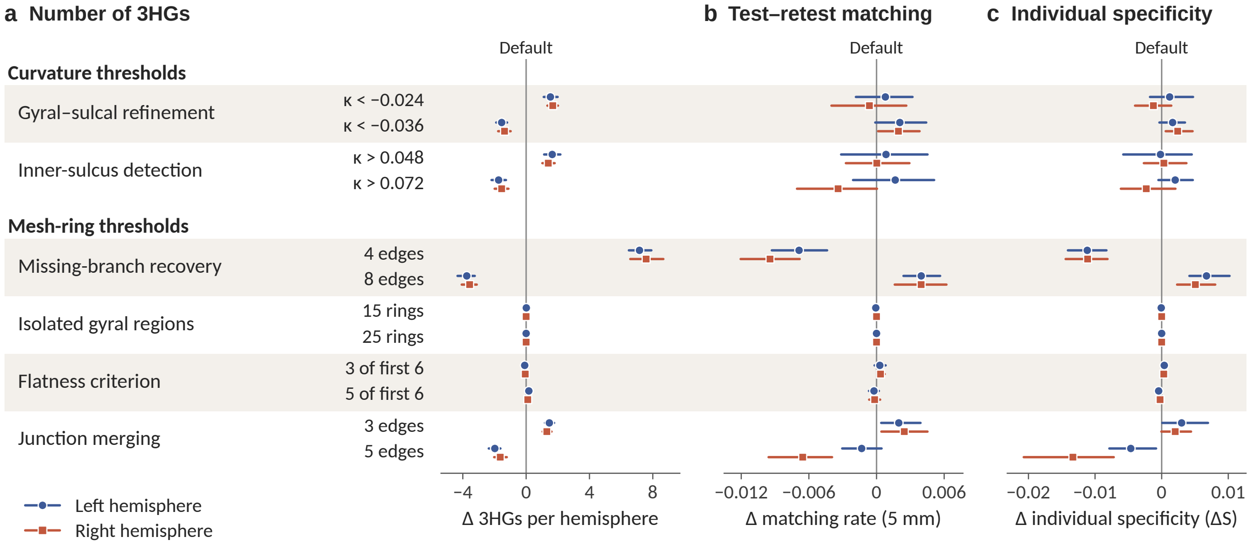


Figure S5: **Sensitivity of 3HG measurements to GyralNet extraction parameters.** Changes in (a) the mean number of detected 3HGs per hemisphere, (b) the 5-mm test–retest matching rate, and (c) individual specificity ($\Delta S$) relative to the default parameter settings. Twelve single-parameter perturbations were evaluated using both acquisitions of 44 HCP-YA Retest participants. Points indicate the estimated differences from the default setting, and horizontal bars represent 95% confidence intervals obtained by family-level bootstrap resampling. Blue and orange indicate the left and right hemispheres, respectively.
